# Spatial Multi-Compartment Remodeling Distinguishes Progressive Pleuroparenchymal Fibroelastosis from Idiopathic Pulmonary Fibrosis and Apical Cap

**DOI:** 10.64898/2026.12.18.775396

**Authors:** Yoshiaki Kinoshita, Toyoshi Yanagihara, Masaki Okamoto, Seidai Sato, Eriko Kinoshita, Yasuhiko Nishioka, Naoki Hamada, Jannik Ruwisch, Jonas C. Schupp, Aurélien Justet, Masayo Yoshimura, So Miyahara, Toshihiko Sato, Makoto Hamasaki, Hiroshi Ishii, Hiroyuki Inoue, Martin RJ Kolb, Masaki Fujita

## Abstract

**Rationale:** Pleuroparenchymal fibroelastosis (PPFE) is a progressive upper-lobe fibroelastotic lung disease with poor prognosis. How PPFE differs spatially from idiopathic pulmonary fibrosis (IPF) and non-progressive apical cap remains unclear.

**Objectives:** To define the spatial epithelial, mesenchymal, immune, and endothelial architecture distinguishing progressive PPFE from IPF and stable apical cap.

**Methods:** We profiled 32 lung specimens (7 controls, 12 IPF, 5 stable apical caps, and 8 PPFE; 591,282 cells; 6,175 genes) by the CosMx Spatial Molecular Imager (Human 6K Discovery Panel), with European 40-case snRNA-seq replication (GSE301982).

**Measurements and Main Results:** Apical cap formed quiescent adventitial-fibroblast fields (35%) lacking fibrotic cores (1.3%) with preserved AT2 proliferation, whereas PPFE formed a continuous active front (51% vs 19%, P = 0.0016) and scar-side lymphocytic niches. GDF15+/ITGB6+ aberrant alveolar type 2 (AAT2) cells peaked at the PPFE transition zone (P = 0.008) with blunted AT2 proliferation (q = 0.0079) and basaloid proximity (P = 0.014). Two stromal axes defined PPFE: AAT2-adjacent POSTN+ IGFBP3/MMP11+ fibroblasts (P = 0.0008; European q = 0.0044; thrombospondin signaling 72% vs 31%) and tissue-wide POSTN− inflammatory remodeling fibroblasts tracking %FVC (*ρ* = −0.622) and stage. PPFE uniquely converged on FOLR2+ APOE+ interstitial macrophages (European-replicated) expressing matrix-retention programs (F13A1/A2M/TIMP2), coupled to PLVAP+/COL15A1+ peribronchial endothelium (P = 0.0078) alongside scar-side lymphoid–macrophage signaling (IL16–CD4, P = 0.031).

**Conclusions:** Progressive PPFE unites epithelial-front failure and elastofibrosis with dual stromal remodeling, scar-side lymphoid circuits, and peribronchial endothelial–FOLR2+ APOE+ macrophage matrix-retention hubs.

**AT A GLANCE COMMENTARY:** *Scientific Knowledge on the Subject:* Pleuroparenchymal fibroelastosis (PPFE) is characterized by upper-lobe pleural fibrosis, intra-alveolar collagenosis, septal elastosis, and alveolar epithelial denudation, yet closely resembles benign pulmonary apical cap histologically. Recent single-nucleus RNA-sequencing identified aberrant cell states in explanted PPFE lungs, but spatial organization across diagnostic biopsies, progression stages, and non-progressive apical cap has remained unresolved.

*What This Study Adds to the Field:* Using 6,175-gene spatial transcriptomics across a 2 × 2 cohort of control, IPF, stable apical cap, and PPFE lungs with independent European validation, we separate shared progressive front failure from upper-lobe elastofibrosis. Progressive PPFE uniquely combines a continuous transition-zone GDF15+/ITGB6+ aberrant AT2–IGFBP3/MMP11+ fibroblast interface, tissue-wide POSTN− inflammatory remodeling fibroblasts tracking lung function decline, perivascular FOLR2+ APOE+ interstitial macrophages expressing matrix-retention programs (F13A1/A2M/TIMP2) reciprocally coupled to PLVAP+/COL15A1+ peribronchial endothelium, and scar-side lymphoid–macrophage signaling.

## INTRODUCTION

Pleuroparenchymal fibroelastosis (PPFE) is a distinct fibrosing interstitial pneumonia characterized by upper-lobe-predominant pleural thickening, subpleural intra-alveolar collagenosis, and alveolar septal elastosis (1–3). Patients experience progressive restrictive ventilatory decline, flattened thoracic cage deformity, recurrent pneumothorax, and high mortality, with limited efficacy of currently approved antifibrotic agents such as nintedanib (4–7).

Two fundamental pathobiological questions remain unresolved. First, although idiopathic pulmonary fibrosis (IPF) and PPFE both progress to end-stage respiratory failure, IPF exhibits usual interstitial pneumonia dominated by collagen deposition (collagenosis), whereas PPFE is dominated by subpleural fibroelastosis with prominent septal elastic-fiber accumulation (8–10). Second, pulmonary apical cap—a common incidental upper-lobe subpleural fibroelastotic lesion—shares dense fibroelastosis with PPFE histologically but remains clinically indolent and non-progressive (11, 12). Because IPF shares clinical progression whereas apical cap shares histologic fibroelastosis with PPFE, comparing PPFE against both comparators establishes a 2 × 2 clinicopathologic design separating programs of progressive fibrogenesis from those of upper-lobe elastofibrosis per se.

Histopathologic studies have identified a transition zone between subpleural fibroelastosis and preserved lung parenchyma where widespread alveolar epithelial denudation and alveolar collapse accompany lesion extension (13, 14). Single-cell and spatial transcriptomic studies in IPF have defined aberrant transitional alveolar type 2 (AT2) and basaloid epithelial states alongside profibrotic fibroblast niches (15–19). Recently, a European single-nucleus RNA-sequencing (snRNA-seq) atlas of explanted PPFE lungs described aberrant basaloid cells at fibroelastotic margins alongside mesenchymal, immune, and vascular alterations (20). However, dissociated nuclear profiles cannot directly map intact microenvironmental neighborhoods and do not include non-progressive apical cap.

To address these gaps, we performed subcellular-resolution, 6,175-gene spatial transcriptomics across 32 lung specimens spanning controls, IPF, long-term stable apical cap, and both SLB and explant PPFE, coupled with independent replication in the 40-case European snRNA-seq cohort (20, 21). By integrating architectural zonation, epithelial-repair profiling, mesenchymal subclustering, myeloid-lymphoid niche analysis, peribronchial endothelial mapping, and distance-weighted spatial cell–cell communication, we define the multi-compartment spatial circuitry that distinguishes progressive PPFE from both IPF and non-progressive apical cap.

## METHODS

### Study Cohort, Clinical Phenotyping, and Ethics

In this multicenter retrospective study, we assembled 32 formalin-fixed paraffin-embedded lung specimens across four Japanese institutions: 7 controls (non-tumorous, non-fibrotic lung from cancer resections), 12 IPF surgical lung biopsies (SLBs), 5 non-progressive pulmonary apical caps (right upper-lobe cancer resections without lower-lobe fibrosis demonstrating ≥2 years [observed 4–8 years] of radiologic stability), and 8 PPFE specimens (5 SLBs, 3 lung transplant explants; Table 1 and Table E1 in the online data supplement). PPFE was diagnosed using definite Watanabe criteria (22) (including secondary cases), apical cap per established histopathologic criteria (11), and IPF per international guidelines (23). One explant (PPFE_2) represented secondary PPFE after bone marrow transplantation and radiotherapy; pre-transplant forced vital capacity (FVC) was unavailable because of pneumothorax. Fukuoka University’s Institutional Review Board (H24-07-006; August 8, 2025) and participating institutions approved the study under the Declaration of Helsinki with opt-out informed consent.

**Table 1.** Clinical and Technical Characteristics of the 32 CosMx Lung Specimens.

| **Characteristic** | **Control (n = 7)** | **IPF (n = 12)** | **Apical cap (n = 5)** | **PPFE (n = 8)** | **PPFE vs IPF *P*** | **PPFE vs Cap *P*** |
|---|---|---|---|---|---|---|
| Specimens (n) | 7 | 12 | 5 | 8 (5 SLB + 3 Explant) | — | — |
| Sampling age, yr (median [range]) | 72.0 (47.0–77.0) [n=7] | 72.0 (59.0–81.0) [n=12] | 69.0 (68.0–79.0) [n=5] | 53.5 (35.0–73.0) [n=8] | 0.0044 | 0.025 |
| Male sex, n/N (%) | 3/7 (42.9%) | 11/12 (91.7%) | 2/5 (40.0%) | 6/8 (75.0%) | 0.537 | 0.293 |
| Procurement | 7/7 Lung cancer resection | 12/12 SLB | 5/5 Lung cancer resection | 5/8 SLB, 3/8 Explant | — | — |
| Tissue format | 7/7 TMA core | 12/12 TMA core | 1 section, 4 unconfirmed | 8/8 Whole section | — | — |
| Sampling lobe | — | 7 Lower, 1 RML, 4 Unspecified | 5/5 RUL (100% Upper) | 6 RUL, 2 LUL (100% Upper) | — | — |
| Ever-smoker, n/N (%) | — | — | 3/5 (60.0%) | 3/8 (37.5%) | — | 0.592 |
| BMI, kg/m² (median [range]) | — | — | 18.9 (16.4–21.5) [n=5] | 18.1 (12.9–23.4) [n=8] | — | 0.522 |
| FVC, L (median [range]) | — | — | 3.04 (2.50–4.74) [n=5] | 1.87 (0.84–2.71) [n=7] | — | 0.0051 |
| %FVC, % predicted (median [range]) | — | — | 120.0 (92.7–152.0) [n=5] | 57.6 (19.6–81.1) [n=7] | — | 0.0013 |
| Lower-lobe CT lesion present, n/N (%) | — | — | 0/5 (0.0%) | 4/8 (50.0%) | — | 0.105 |
| Secondary / underlying condition | 7/7 Lung cancer background | 0/12 | 0/5 (5/5 stable 4-8yr, asymp.) | 1/8 Post-BMT/RT, 1/8 Comorbidity | — | — |
| FOVs per case (median [range]) | 25 (16–25) [n=7] | 16 (16–16) [n=12] | 25 (25–48) [n=5] | 48 (32–55) [n=8] | — | — |
| Cells per case (median [range]) | 7731 (5503–9754) [n=7] | 13287 (9831–18352) [n=12] | 17635 (14138–26063) [n=5] | 32967 (17084–56843) [n=8] | — | — |

Definitions of abbreviations: BMI = body mass index; BMT = bone marrow transplantation; Cap = apical cap; CT = computed tomography; FOV = field of view; FVC = forced vital capacity; IPF = idiopathic pulmonary fibrosis; LUL = left upper lobe; PPFE = pleuroparenchymal fibroelastosis; RML = right middle lobe; RT = radiotherapy; RUL = right upper lobe; SLB = surgical lung biopsy; TMA = tissue microarray. Two-sided exact permutation/rank-sum or Fisher exact *P* values are shown. BMI reflects audited recalculation (PPFE\_6 corrected to 16.6 kg/m²; see Table E1).

### Pathologic Zonation and CosMx 6,175-Gene Spatial Profiling

Hematoxylin and eosin (H&E) sections, supplemented with Elastica van Gieson staining as needed, were reviewed independently by two pulmonary pathologists (Y.K. and M.Y.), resolving discrepancies by consensus. Every PPFE and apical cap CosMx field of view (FOV) was assigned to Subpleural (dense fibroelastosis), Transition (lesion boundary), or Normal (preserved parenchyma) zones (Figure 2A).

**Figure 1.**
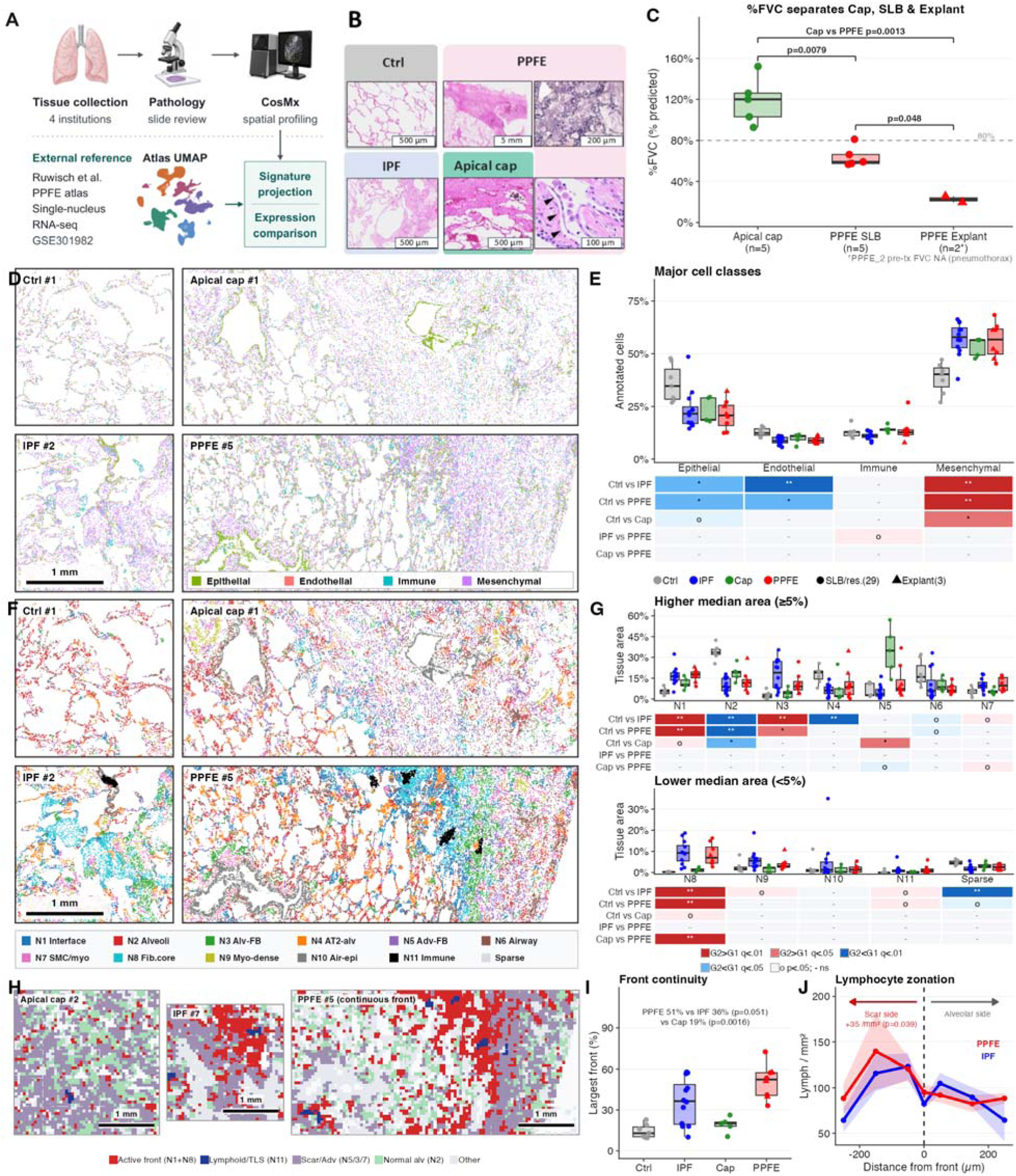
Study design, clinicopathologic separation, spatial cellular/niche atlas, and architectural zonation of progressive PPFE versus IPF and non-progressive apical cap. (A) Multi-institutional workflow combining CosMx 6,175-gene spatial transcriptomics across 32 lung specimens (591,282 cells) with independent validation in a European 40-case snRNA-seq cohort (GSE301982). (B) Representative H&E and Elastica van Gieson histology across all four groups (scale bars as indicated). (C) Pre-sampling %FVC separating stable apical cap (median 120.0%), PPFE SLB (59.1%), and PPFE explant (22.5%; cap vs PPFE *P* = 0.0013, BH *q* = 0.0063; cap vs SLB *P* = 0.0079; SLB vs explant *P* = 0.048). (D) Equal-scale (1:1) spatial maps of the four major cell classes across four representative specimens (Apical cap #1 is horizontally mirrored so the pleural/subpleural side aligns on the right to match PPFE #5; scale bar: 1 mm). (E) Specimen-level proportions of major cell classes (*n* = 32) with aligned five-contrast BH significance matrix (□□*q* < 0.01, □□*q* < 0.05, o nominal *P* < 0.05). (F) Equal-scale spatial maps of 11 spatial niches (N1–N11) plus Sparse tissue across the same specimens (scale bar: 1 mm). (G) Specimen-level niche tissue area shares (≥5%, N1–N7; <5%, N8–N11, Sparse) with aligned five-contrast BH significance matrices. (H) Equal-scale architectural zonation maps (Apical cap #2, IPF #7, PPFE #5; scale bars: 1 mm). (I) Virtual-TMA-matched active-front continuity (% of active front in largest connected component: PPFE 51% vs cap 19%, *P* = 0.0016; vs IPF 36%, *P* = 0.051). (J) Signed-distance lymphocyte density profile (mean ± SE) centered on the active front (0 µm), showing higher scar-side than alveolar-side lymphocyte density within 0–150 µm in PPFE (126.7 vs 91.7 cells/mm², difference +35.0/mm², *P* = 0.039).

**Figure 2.**
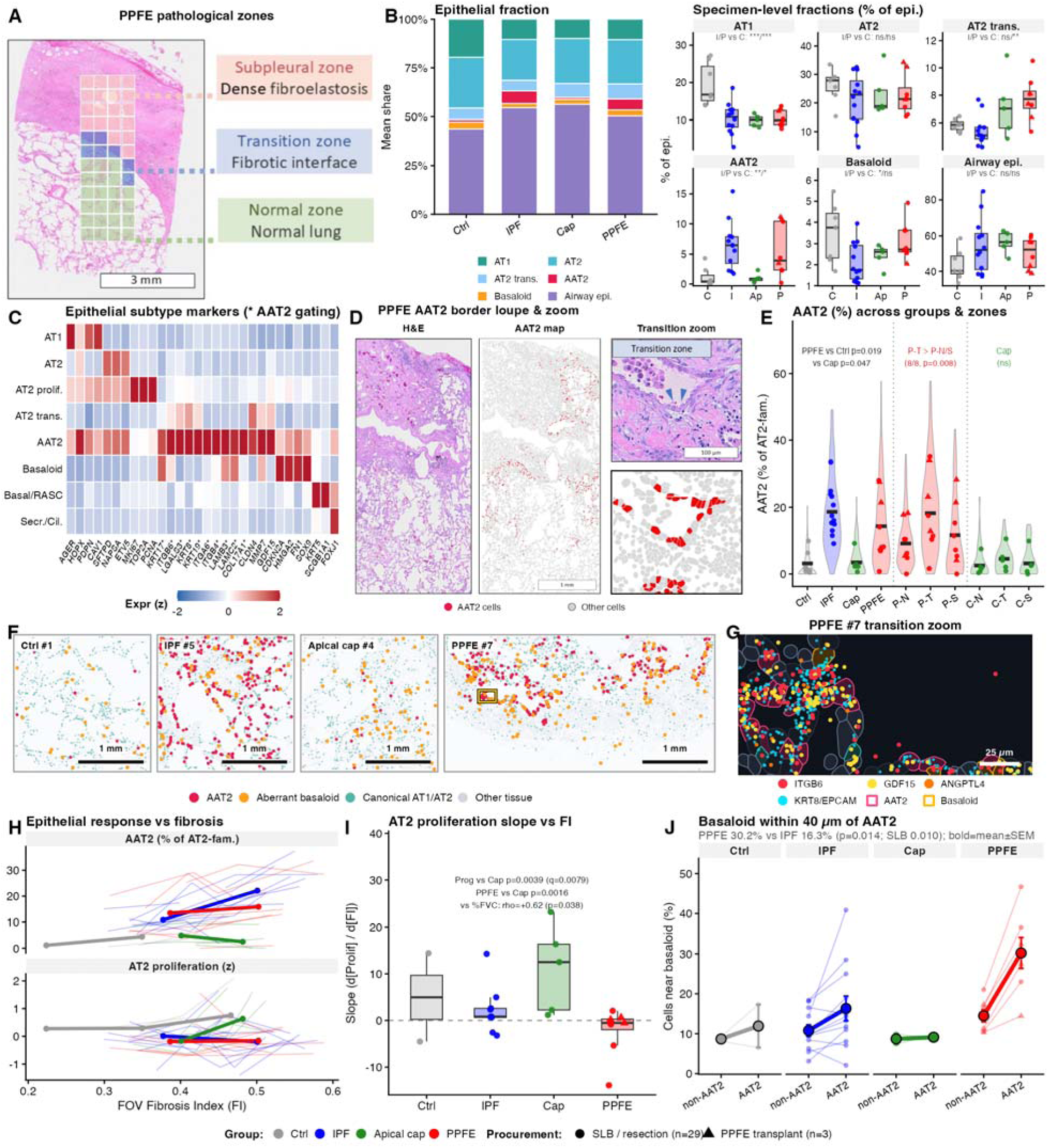
Aberrant alveolar type 2 (AAT2) epithelial remodeling lines the PPFE transition zone and is coupled to blunted AT2 proliferation and aberrant basaloid proximity. **(A)** Pathologic zone sampling architecture mapped onto PPFE H&E histology with overlaid CosMx FOV grid defining Subpleural, Transition, and Normal zones (scale bar: 3 mm). **(B)** Mean epithelial subtype composition (left) and specimen-level fractions (% of epithelial cells, right; IPF/PPFE vs Ctrl □*P* < 0.05, □*P* < 0.01, □□□*P* < 0.001). Operational AAT2 gating is shown in Figure E2A. **(C)** Standardized (*z*) mean expression heatmap of 30 epithelial markers across 8 states ( □marks the 13 AAT2 gating genes). (D) Representative PPFE low-power H&E and matched spatial map (1 mm) demonstrating red AAT2 cells lining the fibroelastotic lesion boundary, with matched high-power transition-zone H&E (100 µm, arrowheads) and AAT2 polygon zoom on the right. **(E)** AAT2 proportion (% of AT2-family) across groups and zones (PPFE vs Ctrl *P* = 0.019, vs cap *P* = 0.047; Transition > Normal/Subpleural in 8/8 PPFE, *P* = 0.008; cap ns). (F) Equal-scale (1:1) epithelial spatial maps across four groups (scale bars: 1 mm; yellow box marks region enlarged in *G*). **(G)** Real-polygon single-molecule zoom (184 × 88 µm) at the PPFE #7 transition zone displaying intracellular *ITGB6*, *GDF15*, *ANGPTL4*, and *KRT8/EPCAM* transcripts (scale bar: 25 µm). (H) Within-specimen trajectories of AAT2 (%) and AT2 proliferation (*z*) across FOV Fibrosis Index (FI). **(I**) Specimen-level AT2 proliferation slope (d[Prolif]/d[FI]: progressive vs cap *P* = 0.0039, BH *q* = 0.0079; vs %FVC *ρ* = +0.62, *P* = 0.038). **(J)** Paired percentage of non-AAT2 versus AAT2 cells within 40 µm of an aberrant basaloid cell (bold = mean ± SEM; PPFE 30.2% vs IPF 16.3%, *P* = 0.014; SLB-only *P* = 0.010).

Sections were profiled on the CosMx Spatial Molecular Imager (Human 6K Discovery Panel; 6,175 genes), yielding 591,282 annotated cells across 833 FOVs after quality control and removal of erythrocytes and unclassified cells (Figure 1A). Neighbor-corrected expression (RNA_core) mitigated lateral spillover for normalization and atlas-guided classification, while raw counts were retained for quality control and pseudobulk testing (Supplemental Methods E1).

### Spatial Niche Modeling, Cell-State Definitions, and Spatial Communication

Spatial niches (N1–N11 plus Sparse) were derived from 50-µm structural-cell neighborhoods across 15 structural categories (Table E3), resolving structural domains (N1–N10) and lymphoid aggregates (N11; Figure 1F) (19). Active-front continuity (N1 + N8 largest connected component) was quantified within size-matched 2.04 × 2.04 mm virtual tissue-microarray windows, and signed-distance lymphocyte densities were compared between scar-side and alveolar-side compartments (0–150 µm; Supplemental Methods E2). Aberrant alveolar type 2 (AAT2) cells (6,876 of 49,483 AT2-family cells) were operationally defined as an AT2-lineage state exceeding the 90^th^ percentile of control AT2-family epithelial remodeling (*z* ≥ −0.105) and adhesion (*z* ≥ 0.385) scores (Figure E2A and Table E2). Local Fibrosis Index (FI), mesenchymal extracellular matrix (ECM) modules (Table E2), inflammatory fibroblast subclustering (21,761 cells; I01–I07, identifying FB_infl_remodel. [I03]), specimen-level edgeR robust quasi-likelihood pseudobulk analysis, paired endothelial neighborhoods, and distance-weighted CellChat (24) (120-µm Gaussian kernel, σ = 60 µm; signal-to-background ratio [SBR] ≥ 1.5; 50-µm sensitivity) are detailed in Supplemental Methods E3–E7.

### External Replication and Statistical Analysis

All primary tests were conducted at the specimen (patient/donor) level using two-sided exact permutation, Wilcoxon rank-sum, signed-rank, or Freedman–Lane permutation (20,000 iterations for age/sex adjustment) with Benjamini–Hochberg (BH) false discovery rate (*q*) correction, eliminating cell- or FOV-level pseudoreplication. External replication used the European 40-case PPFE/IPF/control snRNA-seq atlas (GSE301982, GSE286182) with donor-level difference-in-differences (*DiD*) calibration (Supplemental Methods E8) (20, 21). Sensitivity analyses excluding transplant explants (SLB-only) were performed for primary disease contrasts.

## RESULTS

### Clinicopathologic Separation, Spatial Niche Architecture, and Active-Front Zonation

Clinical and histopathologic profiling separated non-progressive apical cap from progressive PPFE despite shared subpleural fibroelastosis (Figure 1B–C, Table 1, and Figure E1). Apical cap patients (n = 5) had normal lung function (median %FVC, 120.0% [range, 92.7–152.0%]) and 4–8 years of radiologic stability, whereas PPFE SLB (n = 5; median %FVC, 59.1%) and explant (n = 2 with spirometry; 22.5%) showed stepwise decline (cap vs PPFE P = 0.0013, BH q = 0.0063; cap vs SLB P = 0.0079; SLB vs explant P = 0.048). Radiologic lower-lobe lesions were present in 4/8 PPFE cases and 0/5 apical caps, and sampling age was lower in PPFE explants (median, 43 years) than in PPFE SLB (68), apical cap (69), or IPF (72; Table 1).

Across 591,282 cells, equal-scale spatial mapping and specimen-level composition showed epithelial and endothelial loss with mesenchymal expansion in IPF and PPFE versus controls (BH *q* < 0.05; Figure 1D–E). Spatial niche modeling (Figure 1F–G) distinguished progressive fibrosis from benign apical cap: IPF and PPFE lost normal alveoli (N2) and expanded active-interface (N1) and fibrotic-core (N8) niches (*q* < 0.01 vs control), whereas IPF expanded alveolar-wall fibrosis (N3, 18%). Apical cap consisted predominantly of adventitial-fibroblast fields (N5, 35%) and lacked fibrotic cores (N8, 1.3%; cap vs PPFE *q* < 0.01).

Architectural zonation further separated PPFE from mosaic IPF (Figure 1H–J). Within size-matched 2.04 × 2.04 mm windows, PPFE formed a continuous active-front ribbon (N1 + N8 largest connected component, 51%) exceeding apical cap (19%, *P* = 0.0016) and trending above IPF (36%, *P* = 0.051; Figure 1I). Signed-distance profiling within 0–150 µm of the active front showed higher lymphocyte density on the scar side than on the alveolar side in PPFE (126.7 vs 91.7 cells/mm²; difference, +35.0 cells/mm²; *P* = 0.039; Figure 1J), while topological data analysis confirmed progressive alveolar lumen loss (Figure E5B).

### Transition-Zone Aberrant AT2 Accumulation, Blunted AT2 Proliferation, and Aberrant Basaloid Proximity

Because alveolar epithelial denudation characterizes PPFE margins (14) and detachment-associated KRT5−/KRT17+ remodeling states have been linked to active fibrosis (19), we operationally defined remodeling-associated aberrant AT2-family (AAT2) cells beyond canonical aberrant basaloid cells (20) to examine lesion-boundary remodeling. Mapping eight epithelial states across pathologic zones (Figure 2A–C and Figure E2A) revealed canonical AT1 depletion (P < 0.001) and expansion of AAT2 cells (6,876 of 49,483 AT2-family cells) co-expressing remodeling (KRT17, ITGB6, LGALS3, KRT8/19) and hemidesmosomal adhesion (ITGA6, ITGB4, LAMB3, LAMC2, COL17A1) programs while retaining alveolar identity markers (SFTPD, NAPSA, ETV5) relative to aberrant basaloid cells. Low-power H&E and matched spatial maps showed red AAT2 cells lining the PPFE fibroelastotic boundary, matching atypical cuboidal/flattened epithelium on high-power transition-zone views (Figure 2D).

Mean specimen-level AAT2 fractions among AT2-family cells were 3.1% in controls, 3.4% in apical cap, 18.6% in IPF, and 14.3% in PPFE (PPFE vs control *P* = 0.019; vs cap *P* = 0.047), peaking within the Transition zone in 8/8 PPFE specimens (*P* = 0.008 vs Normal/Subpleural), whereas apical cap remained uniformly low (Figure 2E and Figure E2B). Consistent AAT2 expansion replicated in European snRNA-seq (*P* < 0.0001 vs control; *P* = 0.0427 vs IPF). Subpleural remnant AAT2 retained *SFTPD*, *GDF15*, and *CDKN1A* with reduced *CLDN4* (*P* = 0.016; Figure E2C). In a 32-ligand injured-epithelium screen, *GDF15*, *ANGPTL4*, and *CCL2* were higher in PPFE than in IPF (BH *q* < 0.10), and single-molecule zooms confirmed intracellular *ITGB6*, *GDF15*, *ANGPTL4*, and *KRT8/EPCAM* transcripts within adjacent AAT2 and aberrant basaloid cells in the PPFE transition zone (Figure 2F–G).

Across local FOV Fibrosis Index (FI), apical cap preserved an upward AT2 proliferation slope (+11.1), whereas progressive fibrosis blunted AT2 proliferation (progressive vs cap *P* = 0.0039, BH *q* = 0.0079; PPFE vs cap *P* = 0.0016; slope vs %FVC *ρ* = +0.62, *P* = 0.038; Figure 2H–I). Moreover, 30.2% of PPFE AAT2 cells resided within 40 µm of an aberrant basaloid cell versus 16.3% in IPF (*P* = 0.014; SLB-only *P* = 0.010; Figure 2J).

### Dual Mesenchymal Remodeling: Pre-Lesional Priming, AAT2-Interface Polarization, and Tissue-Wide Inflammatory Remodeling Fibroblasts

We profiled 317,036 mesenchymal cells (29-gene markers in Figure E3A) to determine how fibroblast states vary across PPFE lesions. After defining global subtype redistribution and early priming in preserved alveolar regions (Figure 3A–C), we identified two spatially distinct remodeling patterns: an *IGFBP3*/*MMP11*-enriched program in fibroblasts adjacent to AAT2 cells (Figure 3D–H) and a broader, tissue-wide expansion of inflammatory remodeling fibroblasts, including in areas with minimal fibrosis (Figure 3I–O). Across the mesenchymal compartment, activated fibrotic fibroblasts expanded in IPF and PPFE, adventitial fibroblasts dominated apical cap (*q* < 0.05), inflammatory fibroblasts were elevated in both PPFE and apical cap versus IPF (Figure 3A), and *WT1*-negative subpleural fibroblasts remained distinct from mesothelial cells (Figure E3B). Inside preserved N2 alveoli, PPFE alveolar fibroblasts showed an early pre-lesional shift (*IGF1/COL14A1/SFRP2* +0.59 vs control, *P* = 0.030; SLB-only *P* = 0.046; Figure 3B). Six-gene matrix remodeling (*TIMP1, THBS2, SFRP4, IGFBP3, PLAU, MMP11*) was highest in PPFE (vs IPF *P* = 0.00015; vs cap *P* = 0.012), whereas elastic assembly (*FBLN5, EFEMP2, MFAP4, LOX*; *P* = 0.81) and collagen (*COL1A1/1A2/3A1*; *P* = 0.76 vs IPF; *P* = 0.011 vs cap) did not differ from IPF (Figure 3C).

**Figure 3.**
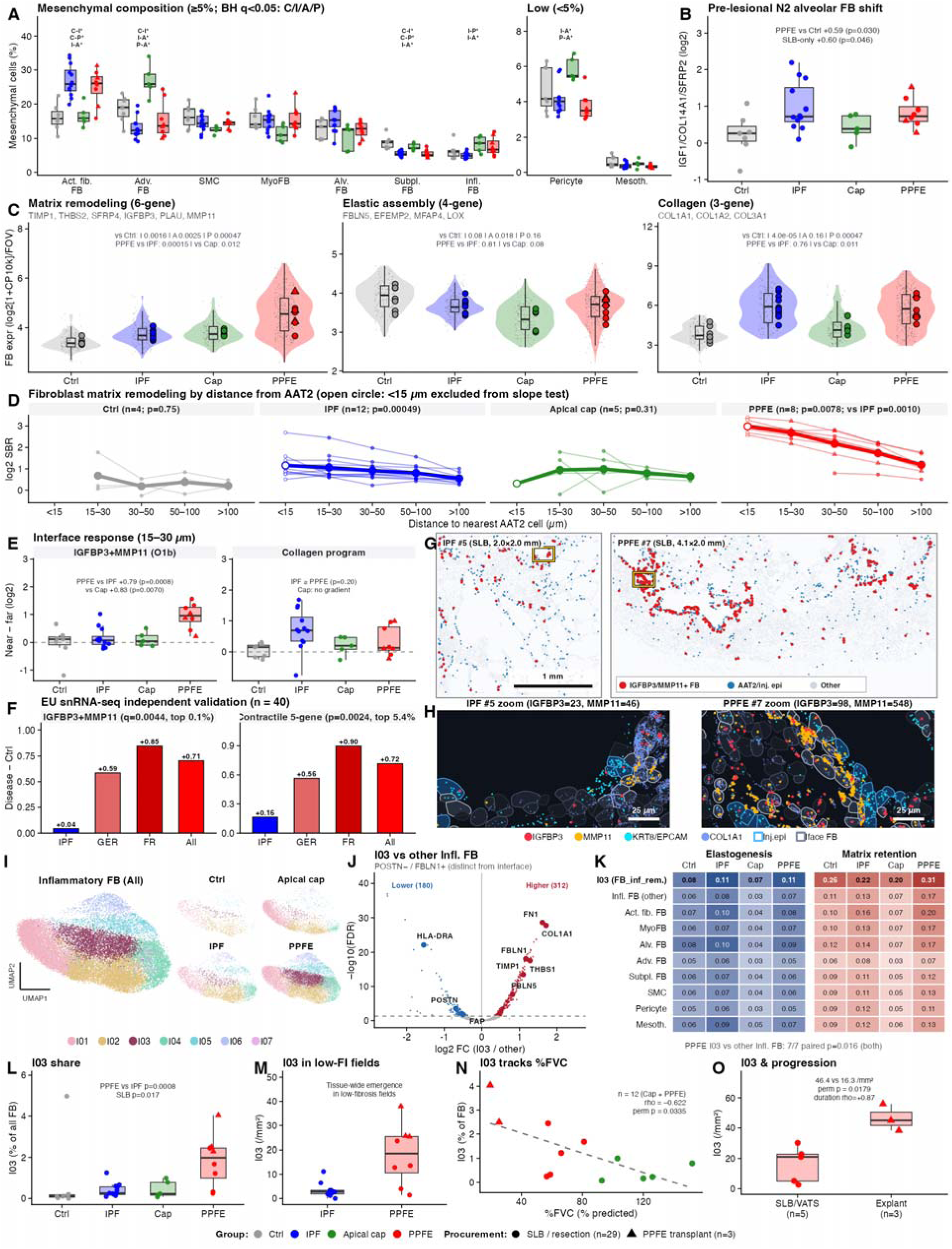
Four-part mesenchymal remodeling architecture of PPFE: global composition, pre-lesional N2 shift, AAT2-interface *IGFBP3*/*MMP11* polarization, and tissue-wide FB_infl_remodel. (I03) progression. **(A)** Specimen-level mesenchymal subtype composition (*n* = 32; top tags indicate pairwise BH *q* < 0.05 contrasts; complete 29-gene dotplot in Figure E3A). (B) Pre-lesional N2 alveolar fibroblast early shift (*IGF1/COL14A1/SFRP2* score: PPFE vs Ctrl +0.59, *P* = 0.030; SLB-only *P* = 0.046). **(C)** Fibroblast expression of matrix remodeling (6-gene; PPFE vs IPF *P* = 0.00015, vs cap *P* = 0.012), elastic assembly (4-gene; *P* = 0.81), and collagen (3-gene; *P* = 0.76) programs. **(D)** Fibroblast 6-gene matrix remodeling by physical distance to the nearest AAT2 cell (open circles <15 µm excluded from primary slope tests; PPFE slope *P* = 0.0078, PPFE vs IPF interaction *P* = 0.0010). **(E)** Adjusted 15–30 µm interface response (*IGFBP3*+*MMP11*: PPFE vs IPF +0.79, *P* = 0.0008; vs cap +0.83, *P* = 0.0070). **(F)** External replication in European 40-case snRNA-seq (*IGFBP3*+*MMP11 q* = 0.0044, contractile 5-gene *P* = 0.0024). **(G)** Equal-scale (1:1) spatial maps of *IGFBP3*/*MMP11*+ interface fibroblasts lining AAT2 in IPF #5 versus PPFE #7 (scale bar: 1 mm). (H) Real-polygon single-molecule zooms (186 × 94 µm; scale bars: 25 µm). (I) UMAP of all 21,761 inflammatory fibroblasts (I01–I07) highlighting PPFE-expanded I03 (FB_infl_remodel.). **(J**) Paired specimen-level volcano comparing I03 against other inflammatory fibroblasts (*POSTN*−/*FBLN1*+). (K) Specimen-weighted elastogenesis and matrix-retention scores across 10 mesenchymal states (PPFE paired *P* = 0.016). (L) Specimen-level I03 share (% of fibroblasts; PPFE vs IPF *P* = 0.0008, SLB-only *P* = 0.017). **(M)** I03 density within low-FI fields. **(N)** Inverse correlation between I03 share and %FVC (*ρ* = −0.622, *P* = 0.0335). (O) I03 density expansion from PPFE SLB to explant (46.4 vs 16.3/mm², *P* = 0.0179; duration *ρ* = +0.87).

Distance modeling anchored on AAT2 cells showed a steeper fibroblast remodeling slope in PPFE (8/8 cases, *P* = 0.0078) than in IPF (interaction *P* = 0.0010; Figure 3D). Within 15–30 µm, *IGFBP3*+*MMP11* was selectively induced in PPFE versus IPF (+0.79, *P* = 0.0008; *IGFBP3* exploratory *q* = 0.06 in a 397-gene interface screen) and apical cap (+0.83, *P* = 0.0070), peaking in the PPFE transition zone (+1.52 vs normal +0.56, *P* = 0.008), while interface collagen showed no PPFE excess (*P* = 0.20; Figure 3E). This axis replicated in the European 40-case snRNA-seq cohort (BH *q* = 0.0044; contractile 5-gene *P* = 0.0024; Figure 3F). Single-molecule zooms resolved *IGFBP3* and *MMP11* expression in fibroblasts adjacent to AAT2 cells in PPFE (Figure 3G–H).

Because inflammatory fibroblasts were expanded in both apical cap and PPFE versus IPF (Figure 3A), we subclustered all 21,761 inflammatory fibroblasts to resolve their transcriptional heterogeneity, identifying seven subclusters (I01–I07; Figure 3I). Among these, cluster I03 was selectively enriched in PPFE (vs IPF *P* = 0.0008; SLB-only *P* = 0.017; Figure 3L). In paired pseudobulk differential expression analysis, I03 upregulated 312 genes (*FN1, COL1A1, FBLN1, THBS1, TIMP1, FBLN5*) while downregulating *POSTN*, *FAP*, and *HLA-DRA* (Figure 3J), and ranked highest across all 10 mesenchymal states in elastogenesis and matrix retention (7/7 PPFE paired *P* = 0.016; Figure 3K). We therefore designated cluster I03 as inflammatory remodeling fibroblasts (FB_infl_remodel.). Transcriptionally orthogonal to localized *POSTN*+ interface fibroblasts (Spearman *ρ* = 0.03 against the interface-fibroblast differential profile), FB_infl_remodel. Expanded tissue-wide including low-FI fields (Figure 3M and Figure E3C), correlated inversely with %FVC across the combined upper-lobe fibroelastosis cohort (apical cap + PPFE, *n* = 12; *ρ* = −0.622, *P* = 0.0335; Figure 3N), and expanded threefold from SLB to explant (46.4 vs 16.3/mm², *P* = 0.0179; disease duration *ρ* = +0.87; Figure 3O).

### Interstitial Macrophage APOE × FOLR2 Convergence, Matrix Retention, and Peri-N11 Circuitry

Interstitial macrophage density rose in PPFE versus IPF (91.5 vs 59.0/mm², P = 0.0115; adjusted vs cap P = 0.040), while T-cell density tracked %FVC (*ρ* = +0.93, P = 0.0075; Figure 4A–C). PPFE versus IPF macrophages upregulated APOE (logFC +1.50, P = 2.5 × 10 ; CosMx +1.24, P = 0.0011; cap vs IPF P = 0.012), THBS1, CEBPD, CDKN1A, SLC2A3, BGN, and PFKFB3 (Figure 4D). Conversely, PPFE versus apical cap showed flat APOE (+0.07, P = 0.44) but higher CD163 (#1, P = 0.0016), SELENOP (P = 0.0016), STAB1, C1QC, F13A1, and FOLR2 (P = 0.0109; Figure 4E). Among perivascular markers, FOLR2 uniquely separated PPFE from both cap and control (P = 0.0022; CD163/SELENOP/STAB1/C1QC vs control P > 0.15), pairing with elastofibrosis-linked APOE in an orthogonal 2 × 2 convergence placing PPFE in the dual-high quadrant (7/8 cases; Figure 4F), replicated in Europe (APOE DiD +0.81, q = 0.0044; LYVE1/C1QB/CD163/MRC1/C1QA/FOLR2/TREM2 z > 2; Figure 4J). Within PPFE (n = 8), FOLR2+ APOE+ versus FOLR2− APOE+ macrophages upregulated F13A1 and A2M (both 8/8, P = 0.0078), TIMP2 (7/8, P = 0.039), STAB1/PLTP/LIPA/C1QC, and CCL2/8/13 without MMP12, TGFB1, or SPP1, suggesting matrix cross-linking and anti-protease retention rather than canonical profibrotic activation (Figure 4G, I). Across 239 shared FOVs, fibroblasts ≤50 µm from dual-positive versus APOE-only macrophages upregulated C3 (8/8, P = 0.0078), CCL19, SFRP2, C7, A2M, and FBLN1 (7/8, P = 0.023) while downregulating COL1A1/3A1, FN1, ACTA2, and IGFBP3 (Figure 4H–I). Dual-positive macrophages localized ≤50 µm from EC_Peribronchial (7/8, P = 0.0156; UMI ≥500: 8/8, P = 0.0078; Figure 4K), alongside peri-N11 myeloid rings (+122.8/mm², q = 0.0004; PPFE P = 0.031; Figure 4L, Figure E5C) and intra-N11 fibroblast CCL19 (+1.09 log , P = 0.0012; Figure 4M).

**Figure 4.**
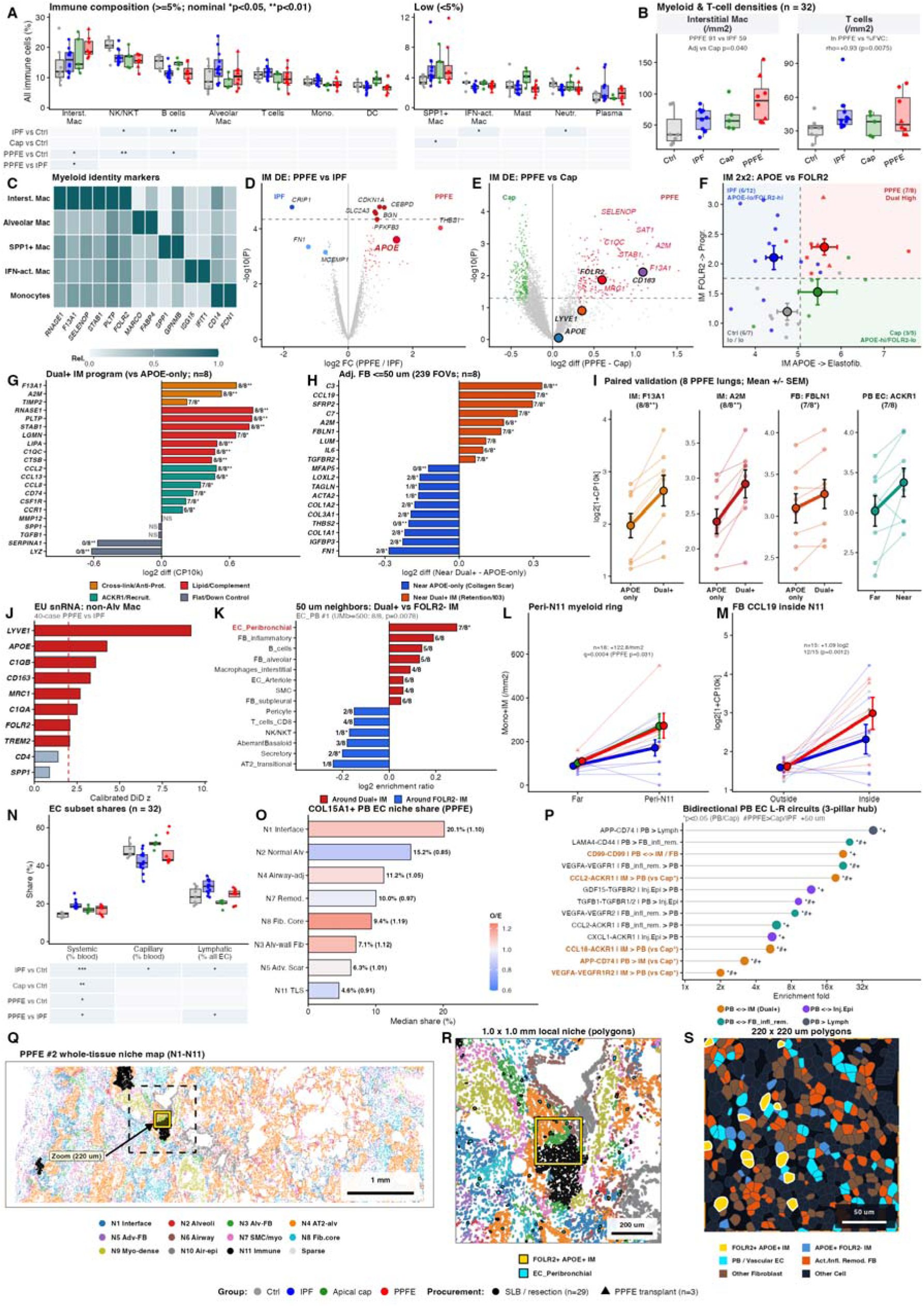
Immune composition, interstitial macrophage APOE × FOLR2 convergence, elastofibrotic matrix-retention programming, peri-N11 lymphoid circuitry, and peribronchial endothelial–macrophage hubs across the 2 × 2 cohort. (A) Specimen-level immune subtype composition (n = 32) with four-contrast nominal significance matrices ( P < 0.05, P < 0.01). (B) Interstitial macrophage (PPFE 91 vs IPF 59/mm², adjusted vs cap P = 0.040) and T-cell (PPFE vs %FVC *ρ* = +0.93, P = 0.0075) densities. (C) Myeloid identity marker heatmap (14 markers across 5 subtypes). (D) Specimen-level edgeR volcano of interstitial macrophages (PPFE vs IPF, 6,175 genes; APOE logFC +1.50, P = 2.5 × 10 ). (E) Unbiased 6,175-gene interstitial macrophage DE comparing PPFE (n = 8) versus apical cap (n = 5; CD163 #1 and SELENOP P = 0.0016, FOLR2 P = 0.0109; APOE flat, P = 0.44). (F) Specimen-level 2 × 2 quadrant convergence of interstitial macrophage APOE versus FOLR2 (n = 32; mean ± SEM crossbars; PPFE 7/8 dual-high). (G) Paired transcriptomic program of FOLR2+ APOE+ versus FOLR2− APOE+ interstitial macrophages within PPFE (n = 8, CP10k; F13A1 and A2M 8/8 P = 0.0078, TIMP2 7/8 P = 0.039; MMP12, TGFB1, and SPP1 flat). (H) Shared-FOV paired DE of fibroblasts within 50 µm of dual-positive versus APOE-only macrophages (239 FOVs, PPFE n = 8; C3 8/8 P = 0.0078, CCL19/SFRP2/C7/FBLN1 7/8 P ≤ 0.023 vs contractile COL1A1/3A1/FN1/ACTA2/IGFBP3 downregulated). (I) Specimen-paired trajectories across all 8 PPFE lungs for macrophage F13A1 and A2M, adjacent fibroblast FBLN1, and adjacent peribronchial EC ACKR1 (bold = mean ± SEM). (J) External European 40-case snRNA-seq replication in non-alveolar macrophages (calibrated DiD z-scores, PPFE vs IPF; red bars z > 2). (K) Paired 0–50 µm cellular neighborhood enrichment around FOLR2+ APOE+ versus FOLR2− APOE+ macrophages in PPFE (n = 8; EC_Peribronchial #1, 7/8 P = 0.0156; UMI ≥ 500 sensitivity 8/8, P = 0.0078). (L) Paired peri-N11 (0–50 µm) versus far (>150 µm) monocyte + interstitial macrophage density (+122.8/mm², q = 0.0004; PPFE P = 0.031). (M) Paired inside-N11 versus outside-N11 fibroblast CCL19 expression (+1.09 log , P = 0.0012). (N) Specimen-level endothelial subset shares (n = 32; markers in Figure E4A). (O) Specimen-median niche share (% of PPFE COL15A1+ peribronchial ECs) colored by observed-to-expected (O/E) enrichment (N1 interface 20.1% #1; N8 core O/E 1.19; N11 4.6%). (P) Ranked bidirectional peribronchial EC spatial CellChat L–R circuits integrating three hubs including PPFE-active PB EC IM loops (gold; P < 0.05 PB/Cap, # PPFE > Cap/IPF, + concordant at 50 µm; Figure E4B–C). (Q–S) Multi-scale spatial mapping of PPFE #2 from whole-tissue niches (Q, N1–N11, 1 mm scale bar; yellow box marks zoom) to 1.0 × 1.0 mm real-cell niche polygons highlighting FOLR2+ APOE+ macrophages (gold) and EC_Peribronchial (cyan; R, 200 µm) and 220 × 220 µm cell polygons (S, 50 µm).

### Peribronchial-Type Endothelial Interface Localization and Bidirectional Signaling Hub

Systemic-type (peribronchial) Ecs expanded and capillary markers declined across all three fibrotic diseases without bulk PPFE excess over IPF (Figure 4N, Figure E4A, D). Within PPFE, COL15A1+ peribronchial Ecs peaked in the transition zone (P = 0.039 vs subpleural; Figure E4B), localizing to the N1 interface (20.1%, #1) and N8 core (O/E 1.19) rather than N11 (4.6%; Figure 4O). Paired 0–50 µm analysis versus capillary Ecs confirmed 8/8 PPFE enrichment (P = 0.0078) of FB_infl_remodel., myofibroblasts, and peribronchial Ecs, with FOLR2+ APOE+ macrophages the top neighbor (7/8, P = 0.0156; FOLR2− P = 0.64). Spatial CellChat showed 3–30× stronger peribronchial signaling (P < 0.025; Figure E4C), uniting fibroblast/epithelial circuits (VEGFA–VEGFR1/2, CCL2/CXCL1–ACKR1, GDF15–TGFBR2, LAMA4–CD44 [25×, P = 0.00017 vs IPF], TGFB1–TGFBR1/2) with PPFE-active EC–macrophage loops (CCL2–ACKR1 19×, CCL18–ACKR1 5.3×, APP–CD74 3.2×, VEGFA–VEGFR1R2 2.0×, CD99–CD99; P < 0.035 vs silent apical cap; Figure 4P). Multi-scale PPFE #2 mapping resolved FOLR2+ APOE+ macrophages apposed to peribronchial microvessels and remodeling fibroblasts along the N11–airway–transition corridor (Figure 4Q–S).

### Distance-Weighted Spatial Cell–Cell Communication Across the Interface and N11 Hubs

Distance-weighted spatial CellChat with shared-FOV controls evaluated Hub 1 (epithelial interface) and Hub 2 (N11 lymphoid niche; Figure 5 and Figure E6). In Hub 1, total input was higher to interface than distant fibroblasts in IPF (*P* = 0.047) and PPFE (*P* = 0.039; Figure 5B). Excluding structural ECM (*COLLAGEN, FN1, LAMININ*), total non-structural communication was similar in PPFE (0.057) and IPF (0.058), but PPFE skewed FB → Epi signaling toward thrombospondin (*THBS*, 72% vs 31% in IPF; Figure 5A), led nominally by *THBS1–SDC1* (*P* = 0.0095; vs cap *P* = 0.027), *COL4A1–SDC1* (*P* = 0.023), *THBS2–SDC1*, and *THBS1–ITGA3/ITGB1* (*P* = 0.022; individual Hub 1 pairs BH *q* ≥ 0.10 and attenuated in SLB-only; Figure 5C–D). In Hub 2, PPFE doubled N11 → interstitial macrophage MHC-II share (27% vs 11%) alongside secreted COMPLEMENT (25%), GALECTIN (18%), MIF (15%), and IL16 (8%; Figure 5E). Crucially, peri-N11 interstitial macrophage input exceeded distant interstitial macrophages in 6/6 PPFE cases (*P* = 0.031) but not IPF (*P* = 0.24; Figure 5F), led by *IL16–CD4* (BH *q* < 0.10, *P* = 0.0020; SLB-only *P* = 0.014; concordant at 50 µm), *APP–CD74*, and *MIF–CD74/CD44/CXCR4* (Figure 5G–H). Integrating Figures 1–5 yields a 2 × 2 model and spatial schematic of PPFE (Figure 6A–B).

**Figure 5.**
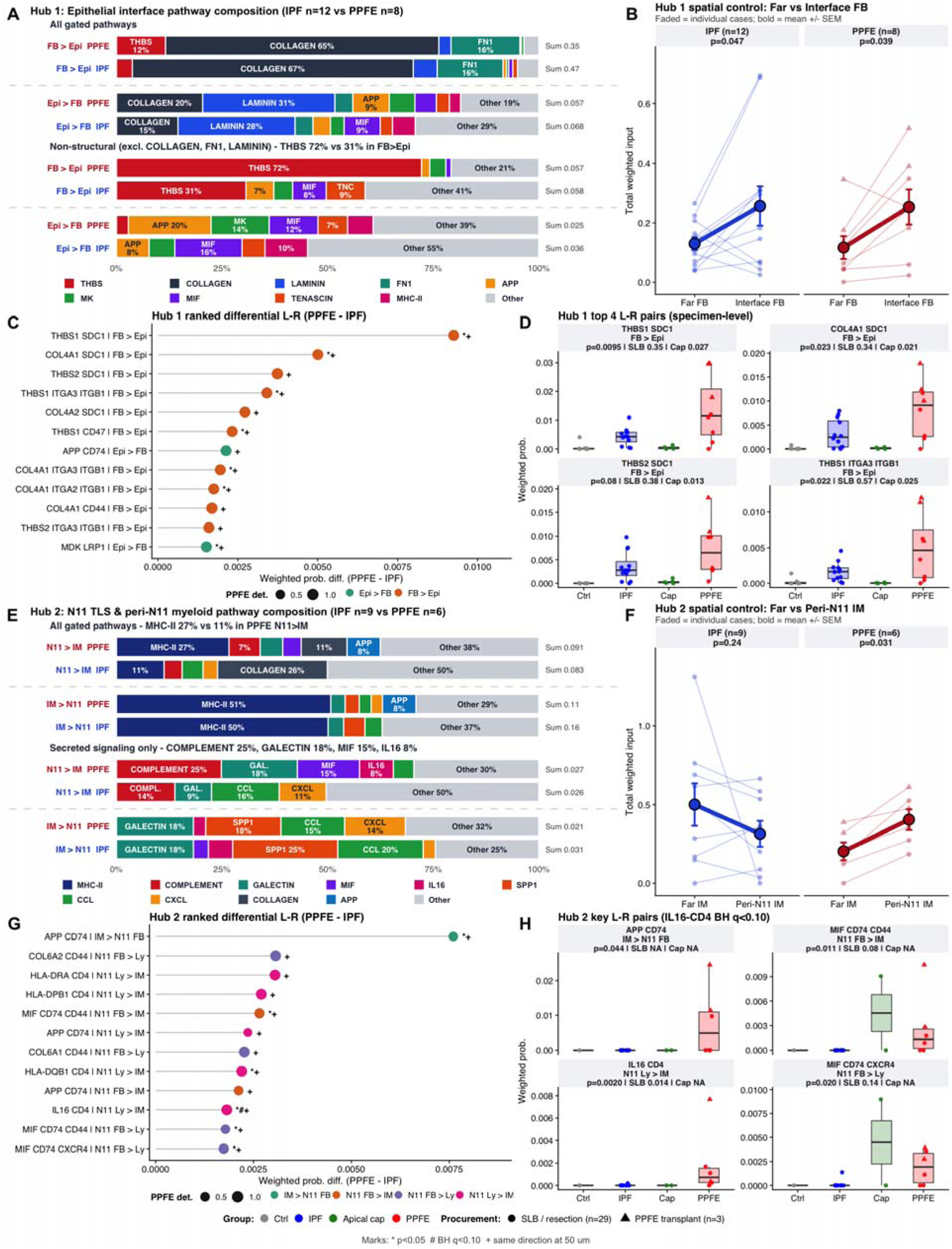
Distance-weighted spatial cell–cell communication across the epithelial-interface and N11 lymphoid hubs. **(A)** Hub 1 (Injured Epi Interface FB) pathway composition as direct-labeled 100% horizontal stacked bars (120 µm Gaussian kernel, SBR ≥ 1.5) comparing PPFE (*n* = 8) and IPF (*n* = 12) across all pathways (top) and non-structural signaling excluding *COLLAGEN*, *FN1*, and *LAMININ* (bottom; *THBS* 72% in PPFE vs 31% in IPF). **(B)** Within-specimen, shared-FOV spatial control comparing weighted input to Far FB versus Interface FB (bold = mean ± SEM; IPF *P* = 0.047, PPFE *P* = 0.039). **(C–D)** Top 12 ranked Hub 1 differential L–R pairs (PPFE − IPF; *P* < 0.05, + concordant at 50 µm) and four-group distributions of top four pairs (*THBS1–SDC1*, *COL4A1–SDC1*, *THBS2–SDC1*, *THBS1–ITGA3+ITGB1*). **(E)** Hub 2 (N11 lymphoid niche Peri-N11 interstitial macrophage) pathway composition comparing PPFE (*n* = 6) and IPF (*n* = 9; *MHC-II* 27% vs 11%; secreted *COMPLEMENT* 25%, *GALECTIN* 18%, *MIF* 15%, *IL16* 8%). **(F)** Shared-FOV spatial control comparing distant versus Peri-N11 interstitial macrophages (increased in 6/6 PPFE, *P* = 0.031; IPF *P* = 0.24). **(G–H)** Top 12 ranked Hub 2 differential L–R pairs (# BH *q* < 0.10, met by *IL16–CD4*) and four-group distributions of four key pairs (*APP–CD74*, *MIF– CD74+CD44*, *IL16–CD4* [*P* = 0.0020, SLB-only *P* = 0.014], *MIF–CD74+CXCR4*).

**Figure 6.**
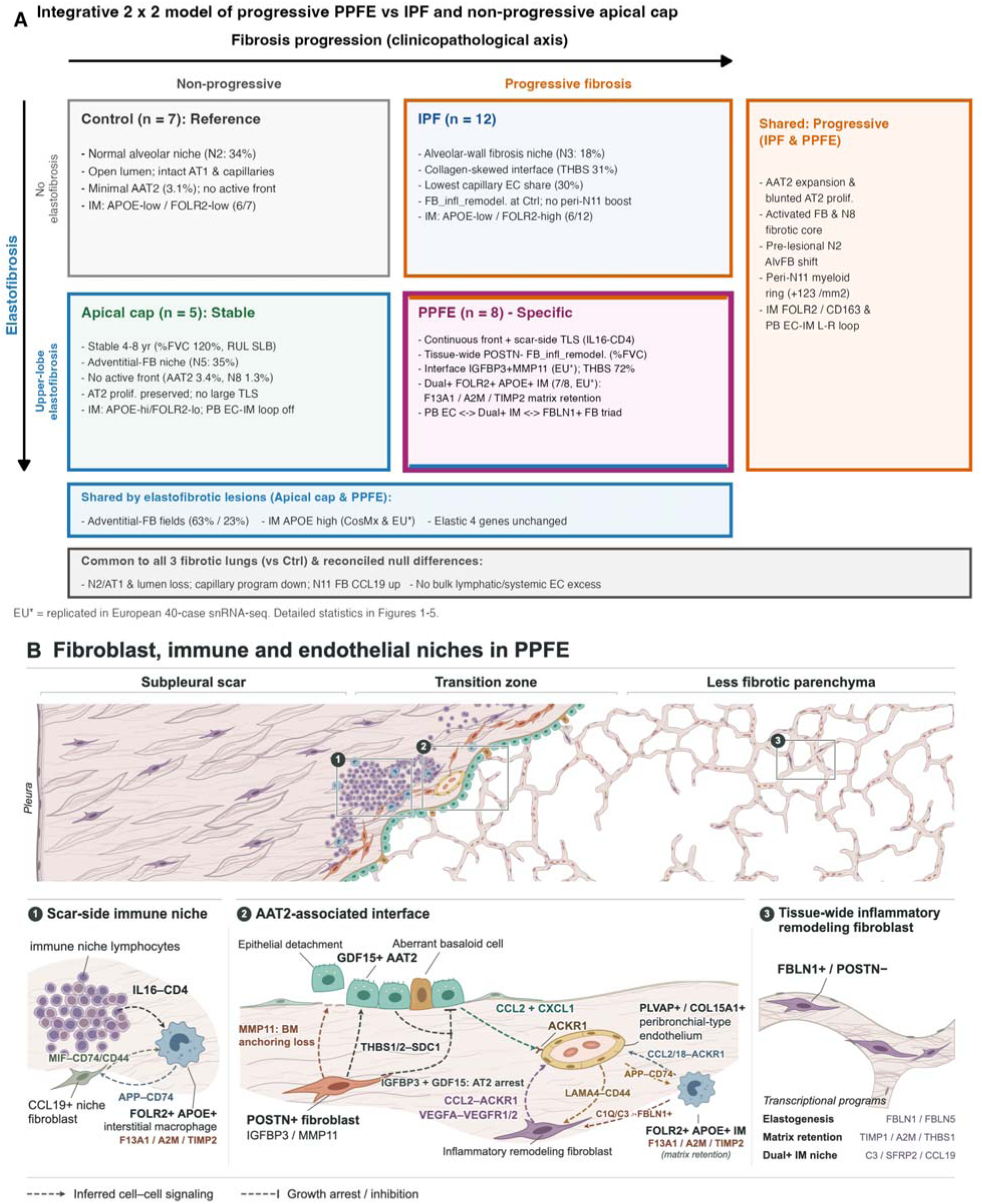
Integrative 2 × 2 clinicopathologic–molecular model and spatial schematic of fibroblast, immune, and endothelial niches in PPFE. (A) Synthesized 2 × 2 conceptual model organizing Figures 1–5 along fibrosis progression (horizontal, including IM FOLR2/CD163 and PB EC–IM loops) and upper-lobe elastofibrosis (vertical, including shared IM APOE), separating stable apical cap (APOE-high/FOLR2-low, PB EC–IM loop off) from PPFE-specific dual-positive FOLR2+ APOE+ macrophage matrix retention (F13A1/A2M/TIMP2) and multi-niche remodeling (EU = replicated in European 40-case snRNA-seq). (B) Graphical summary illustrating spatial architecture across subpleural scar, transition zone, and less fibrotic parenchyma (top) and three defining PPFE microenvironments (bottom): scar-side immune niche (N11 lymphocytes → FOLR2+ APOE+ interstitial macrophage via IL16–CD4), AAT2-associated interface (POSTN+ IGFBP3/MMP11+ fibroblasts → GDF15+ AAT2/basaloid via THBS alongside an interface vascular–immune–stromal triad linking PLVAP+/COL15A1+/ACKR1+ peribronchial endothelium, perivascular FOLR2+ APOE+ macrophages [F13A1/A2M/TIMP2] via CCL2/18–ACKR1 and APP–CD74, and inflammatory remodeling fibroblasts via C1Q/C3 and FBLN1+ retention), and tissue-wide FBLN1+/POSTN− inflammatory remodeling fibroblasts carrying elastogenesis, matrix-retention (TIMP1/A2M/THBS1), and dual-positive IM niche (C3/SFRP2/CCL19) programs.

## DISCUSSION

By combining 6,175-gene spatial transcriptomics across a 2 × 2 cohort of control, IPF, stable apical cap, and SLB/explant PPFE lungs with European snRNA-seq replication, this study separates programs of active fibrotic progression from those of upper-lobe elastofibrosis (Figure 6A). PPFE combined features shared with IPF and apical cap with a distinct spatial arrangement of epithelial, stromal, vascular, and immune cell states. Together, these findings support a model in which progressive PPFE arises at the intersection of shared progressive epithelial-front failure and an upper-lobe elastofibrotic substrate, amplified by coordinated remodeling across interconnected stromal, vascular, and immune niches (Figure 6B).

Including radiologically stable apical cap (%FVC 120%, 4–8 years stable) provides an essential comparator absent from dissociated explant atlases (20). Apical cap and PPFE shared adventitial-fibroblast fields (N5), elevated inflammatory fibroblasts, higher interstitial macrophage *APOE* (replicated in Europe), and unchanged bulk elastic-assembly expression, indicating an upper-lobe elastofibrotic substrate rather than active progression. Conversely, apical cap lacked fibrotic cores (N8, 1.3%) and preserved AT2 proliferative reserve (+11.1), likely enabling re-epithelialization that confines subpleural fibroelastosis to an indolent scar. In IPF and PPFE, blunted AT2 proliferation tracked %FVC decline, and PPFE AAT2 cells lined a continuous transition zone—distinct from mosaic IPF foci—co-expressing alveolar identity with hemidesmosomal adhesion (*ITGA6/ITGB4/COL17A1*), remodeling (*KRT17/ITGB6*), and hypoxia- and stress-associated ligands (*GDF15/ANGPTL4/CCL2*) near aberrant basaloid cells.

Notably, telomere-related gene mutations, thoracic radiotherapy, and alkylating chemotherapy are established risk factors for PPFE (3, 4, 25, 26), supporting alveolar epithelial injury and premature stem-cell senescence as plausible initiating triggers of disease onset. Mechanistically, sustained apical mechanical tension and subpleural ischemia may exhaust alveolar stem-cell renewal across a unified subpleural wave, trapping injured AT2 cells in an adhesive, non-regenerative AAT2 state that fails to restore AT1 monolayers—perpetuating epithelial denudation, alveolar collapse, and intra-alveolar fibroelastosis (14, 19, 27–31).

Another central finding is the bifurcation of PPFE stromal remodeling into two transcriptionally orthogonal fibroblast axes (Spearman *ρ* = 0.03). Beneath transition-zone AAT2 cells (15–30 µm), *POSTN*+ interface fibroblasts mount a PPFE-enriched *IGFBP3*/*MMP11* program replicating in European PPFE, supporting epithelial–fibroblastic crosstalk as a fibrogenic driver (32, 33). Here, non-structural FB → Epi signaling shifts toward *THBS1/2–SDC1* and *THBS1–ITGA3/ITGB1* (72% vs 31%), forming a matricellular loop alongside epithelial *ITGB6* that activates latent TGF-β. Biochemically, unlike classical elastases, *MMP11* spares native elastin and fibrillar collagen while cleaving pericellular anchoring substrates (such as collagen VI and α1-antitrypsin), which—together with co-induced *PLAU* and hypoxia-associated *ANGPTL4*—may destabilize basement-membrane tethering and promote epithelial denudation and alveolar collapse. Concurrently, fibroblast-derived *IGFBP3* and AAT2-derived *GDF15* plausibly impose a dual brake on AT2 proliferation and repair, locking collapsed septal elastin in place while reinforcing profibrotic matrix deposition. Simultaneously, extending into low-fibrosis parenchyma alongside *IGF1/COL14A1/SFRP2* priming of N2 alveolar fibroblasts, *POSTN*−/*FBLN1*+ inflammatory remodeling fibroblasts carry the highest elastogenesis (*FBLN1, FBLN5*) and matrix-retention (*TIMP1, THBS1*) scores, track %FVC decline, and expand threefold from SLB to explant. Cooperatively, tissue-wide inflammatory remodeling fibroblasts may promote elastic-fiber stabilization and suppress matrix degradation ahead of the lesion, stiffening the upper-lobe scaffold for rapid consolidation once the *POSTN*+ AAT2 front arrives. Separating localized interface from tissue-wide stromal axes reconciles fibroblast taxonomies (17, 20, 34, 35) and may explain limited efficacy of single-pathway antifibrotics in PPFE (5, 6).

Vascular–immune profiling unifies peribronchial endothelial remodeling with macrophage matrix retention. Although bulk systemic and lymphatic EC shares matched IPF—while histologic lymphatic area increases in PPFE (36)—PLVAP+/COL15A1+ peribronchial Ecs concentrated at N1 and N8, integrating AAT2 (CCL2/CXCL1, GDF15) and FB_infl_remodel. (CCL2, VEGFA) inputs onto ACKR1+/VEGFR+ endothelium while signaling via LAMA4–CD44 and TGFB1–TGFBR1/2. Separating interstitial macrophages along orthogonal lipid-handling (APOE) and perivascular resident-macrophage surface-receptor (FOLR2) axes explains why elastofibrosis stalls in apical cap yet progresses in PPFE. Whereas shared APOE reflects alveolar-collapse lipid handling, PPFE converges on Europe-replicated FOLR2+ APOE+ perivascular macrophages expressing cross-linking (F13A1) and anti-protease (A2M, TIMP2) programs without MMP12/TGFB1/SPP1. Unlike apical cap, where EC–macrophage circuits are silent, PPFE dual-positive macrophages reciprocally couple with ACKR1+ peribronchial endothelium (CCL2/CCL18–ACKR1, APP–CD74, VEGFA–VEGFR) and abut FBLN1+/SFRP2+/C3+/A2M+ matrix-retention fibroblasts rather than contractile COL1A1+/IGFBP3+ myofibroblasts. Behind this belt, CCL19+ N11 fibroblasts (37) organize peri-N11 myeloid rings sustained by IL16–CD4 and MIF/APP– CD74 signaling (38, 39).

Several limitations merit note. First, our PPFE cohort comprised 8 specimens (5 SLBs, 3 explants), with younger sampling age in explants; procurement differences were addressed via individual plotting and SLB-only analyses, though independent spatial cohorts remain needed. Second, AAT2 is operationally defined, and the 6,175-gene panel excludes transcripts such as *ELN* and *LOXL1*, requiring snRNA-seq integration and protein validation. Third, CellChat reflects mRNA proximity rather than proven receptor activation. Finally, cross-sectional sampling cannot prove temporal causality, as %FVC correlations spanned apical cap and PPFE and transcript levels do not directly measure regeneration rates or net ECM turnover.

In conclusion, spatial multi-compartment profiling distinguishes progressive PPFE from IPF and stable apical cap, defining a coordinated architecture linking transition-zone AAT2 arrest, POSTN+ interface IGFBP3/MMP11–THBS signaling, tissue-wide POSTN− inflammatory remodeling fibroblasts, scar-side N11 lymphoid-macrophage circuits, and peribronchial endothelial–FOLR2+ APOE+ macrophage matrix-retention hubs.

## DECLARATIONS

### Ethics Approval

Approved by the Institutional Review Board of Fukuoka University (approval no. H24-07-006; August 8, 2025) and participating institutions in accordance with the Declaration of Helsinki; written informed consent was waived with an opt-out procedure.

## Data Availability

External snRNA-seq datasets are publicly available at GEO (GSE301982, GSE286182). Spatial transcriptomic data and analysis code generated in this study are available from the corresponding author upon reasonable request.

## Author Contributions

Y.K., T.Y., and M.O. conceived and designed the study. Y.K. and T.Y. performed primary data analysis and drafted the manuscript. M.Y. and M.H. performed pathology review. J.R., J.C.S., and A.J. contributed external snRNA-seq validation data, interpretation, and critical manuscript revision. M.K. contributed interpretation and critical manuscript revision. M.O., S.S., E.K., Y.N., N.H., S.M., T.S., H.I., H. Inoue, and M.F. contributed specimens, clinical data, interpretation, and critical manuscript revision. All authors approved the final manuscript.

## Acknowledgments

The authors thank Ms. M. Onitsuka (Department of Pathology, Fukuoka University School of Medicine and Hospital) and Mr. R. Hayashida (Department of Pathology, Fukuoka University Chikushi Hospital) for skillful assistance with tissue preparation.

## Online Data Supplement

This article has an online data supplement, which is accessible from this issue’s table of contents online at www.atsjournals.org.

## FIGURE LEGENDS AND FIGURES

**Global Conventions Across Figures:** Disease groups are consistently ordered and colored as Control (Ctrl, *n* = 7, gray), IPF (*n* = 12, blue), non-progressive apical cap (Cap, *n* = 5, green), and PPFE (*n* = 8 [5 SLB + 3 transplant explants], red). Individual specimen points denote procurement: circles (●) = SLB or lung cancer resection (*n* = 29); triangles (▴) = PPFE lung transplant explant (*n* = 3: PPFE_1–3). All primary tests are specimen-level. Boxplots show median, interquartile range (IQR), and 1.5× IQR whiskers. Comparative spatial tissue maps use identical 1:1 physical scaling.

## REFERENCES

1. Reddy TL, Tominaga M, Hansell DM, et al. Pleuroparenchymal fibroelastosis: a spectrum of histopathological and imaging phenotypes. Eur Respir J 2012;40:377–385.

2. Travis WD, Costabel U, Hansell DM, et al. An official American Thoracic Society/European Respiratory Society statement: update of the international multidisciplinary classification of the idiopathic interstitial pneumonias. Am J Respir Crit Care Med 2013;188:733–748.

3. Chua F, Desai SR, Nicholson AG, et al. Pleuroparenchymal fibroelastosis: a review of clinical, radiological, and pathological characteristics. Ann Am Thorac Soc 2019;16:1351–1359.

4. Cottin V, Si-Mohamed S, Diesler R, et al. Pleuroparenchymal fibroelastosis. Curr Opin Pulm Med 2022;28:432– 440.

5. Nasser M, Si-Mohamed S, Turquier S, et al. Nintedanib in idiopathic and secondary pleuroparenchymal fibroelastosis. Orphanet J Rare Dis 2021;16:419.

6. Kinoshita Y, Miyamura T, Ikeda T, Ueda Y, Yoshida Y, Kushima H, et al. Limited efficacy of nintedanib for idiopathic pleuroparenchymal fibroelastosis. Respir Investig 2022;60:562–569.

7. Ishii H, Kinoshita Y, Hamada N, et al. Idiopathic pleuroparenchymal fibroelastosis: diagnosis and management. Expert Rev Respir Med 2025;19:697–708.

8. Enomoto N, Kusagaya H, Oyama Y, et al. Quantitative analysis of lung elastic fibers in idiopathic pleuroparenchymal fibroelastosis (IPPFE): comparison of clinical, radiological, and pathological findings with those of idiopathic pulmonary fibrosis (IPF). BMC Pulm Med 2014;14:91.

9. Kinoshita Y, Watanabe K, Ishii H, et al. Proliferation of elastic fibres in idiopathic pulmonary fibrosis: a whole-slide image analysis and comparison with pleuroparenchymal fibroelastosis. Histopathology 2017;71:934–942.

10. Kinoshita Y, Ishii H, Nabeshima K, Watanabe K. The pathogenesis and pathology of idiopathic pleuroparenchymal fibroelastosis. Histol Histopathol 2021;36:291–303.

11. Lagstein A. Pulmonary apical cap—what’s old is new again. Arch Pathol Lab Med 2015;139:1258–1262.

12. Gamble JL, Müller NL, Churg A, Bilawich AM. Pleuroparenchymal fibroelastosis: update on CT and histologic findings. Radiol Cardiothorac Imaging 2025;7:e240382.

13. Kinoshita Y, Ishii H, Kushima H, Fujita M, Nabeshima K, Watanabe K. Role of alveolar collapse in idiopathic pleuroparenchymal fibroelastosis. Sarcoidosis Vasc Diffuse Lung Dis 2020;37:212–217.

14. Zaizen Y, Tachibana Y, Kashima Y, et al. Alveolar epithelial denudation is a major factor in the pathogenesis of pleuroparenchymal fibroelastosis. J Clin Med 2021;10:895.

15. Adams TS, Schupp JC, Poli S, et al. Single-cell RNA-seq reveals ectopic and aberrant lung-resident cell populations in idiopathic pulmonary fibrosis. Sci Adv 2020;6:eaba1983.

16. Habermann AC, Gutierrez AJ, Bui LT, et al. Single-cell RNA sequencing reveals profibrotic roles of distinct epithelial and mesenchymal lineages in pulmonary fibrosis. Sci Adv 2020;6:eaba1972.

17. Tsukui T, Sun KH, Wetter JB, et al. Collagen-producing lung cell atlas identifies multiple subsets with distinct localization and relevance to fibrosis. Nat Commun 2020;11:1920.

18. Franzén L, Olsson Lindvall M, Hühn M, et al. Mapping spatially resolved transcriptomes in human and mouse pulmonary fibrosis. Nat Genet 2024;56:1725–1736.

19. Vannan A, Lyu R, Williams AL, et al. Spatial transcriptomics identifies molecular niche dysregulation associated with distal lung remodeling in pulmonary fibrosis. Nat Genet 2025;57:647–658.

20. Ruwisch J, Cazes A, Leiber LM, et al. The pleuroparenchymal fibroelastosis atlas reveals aberrant cell states and their zonation as an alternate roadmap to lung fibrosis. Sci Adv 2026;12:eaeb5967.

21. National Center for Biotechnology Information. Gene Expression Omnibus: GSE301982, The pleuroparenchymal fibroelastosis atlas reveals aberrant cell states and their zonation as an alternate roadmap to lung fibrosis. 2026.

22. Watanabe K, Ishii H, Kiyomi F, et al. Criteria for the diagnosis of idiopathic pleuroparenchymal fibroelastosis: a proposal. Respir Investig 2019;57:312–320.

23. Raghu G, Remy-Jardin M, Richeldi L, et al. Idiopathic Pulmonary Fibrosis (an Update) and Progressive Pulmonary Fibrosis in Adults: An Official ATS/ERS/JRS/ALAT Clinical Practice Guideline. Am J Respir Crit Care Med 2022;205:e18–e47.

24. Jin S, Guerrero-Juarez CF, Zhang L, et al. Inference and analysis of cell-cell communication using CellChat. Nat Commun 2021;12:1088.

25. Newton CA, Batra K, Torrealba J, et al. Telomere-related lung fibrosis is diagnostically heterogeneous but uniformly progressive. Eur Respir J 2016;48:1710–1720.

26. Nunes H, Jeny F, Bouvry D, et al. Pleuroparenchymal fibroelastosis associated with telomerase reverse transcriptase mutations. Eur Respir J 2017;49:1602022.

27. Sucre JM, Bock F, Negretti NM, et al. Alveolar repair following LPS-induced injury requires cell-ECM interactions. JCI Insight 2023;8:e167211.

28. Te Molder L, de Pereda JM, Sonnenberg A. Regulation of hemidesmosome dynamics and cell signaling by integrin α6β4. J Cell Sci 2021;134:jcs259004.

29. Wu H, Yu Y, Huang H, et al. Progressive pulmonary fibrosis is caused by elevated mechanical tension on alveolar stem cells. Cell 2020;180:107–121.e17.

30. Weeratunga P, Hunter B, Sergeant M, et al. Temporo-spatial cellular atlas of the regenerating alveolar niche in idiopathic pulmonary fibrosis. Nat Commun 2025;16:7150.

31. von Hardenberg S, Maier P, Christian L, et al. Pleuroparenchymal fibroelastosis in a monogenic mitochondrial DNA depletion syndrome. Eur Respir J 2026:2600791.

32. Selman M, Pardo A. Idiopathic pulmonary fibrosis: an epithelial/fibroblastic cross-talk disorder. Respir Res 2002;3:3.

33. Chambers RC, Mercer PF. Mechanisms of alveolar epithelial injury, repair, and fibrosis. Ann Am Thorac Soc 2015;12:S16–S20.

34. Buechler MB, Pradhan RN, Krishnamurty AT, et al. Cross-tissue organization of the fibroblast lineage. Nature 2021;593:575–579.

35. Tsukui T, Wolters PJ, Sheppard D. Alveolar fibroblast lineage orchestrates lung inflammation and fibrosis. Nature 2024;631:627–634.

36. Kinoshita Y, Watanabe K, Ishii H, Kushima H, Fujita M, Nabeshima K. Significant increases in the density and number of lymphatic vessels in pleuroparenchymal fibroelastosis. Histopathology 2018;73:417–427.

37. Yang Z, Cao G, Tan X, et al. Distinct mural cells and fibroblasts promote pathogenic plasma cell accumulation in idiopathic pulmonary fibrosis. Eur Respir J 2025;65:2401114.

38. Liu B, Li F, Wang Y, et al. APP-CD74 axis mediates endothelial cell-macrophage communication to promote kidney injury and fibrosis. Front Pharmacol 2024;15:1437113.

39. Wang J, Zhao W, Dilixiati N, et al. Inhibition of macrophage migration inhibitory factor attenuates bleomycin-induced murine pulmonary fibrosis via the MAPK pathway. Respir Res 2026. doi:10.1186/s12931-026-03722-2.

