## Supplementary material for "Spatial Multi-Compartment Remodeling Distinguishes Progressive Pleuroparenchymal Fibroelastosis from Idiopathic Pulmonary Fibrosis and Apical Cap": Online Data Supplement

**SUPPLEMENTAL METHODS**

**Supplemental Methods E1. Study Cohort, Pathologic Zonation, Data Preprocessing, Neighbor Correction (RNA_core), Integration, and Cell Classification:** Formalin-fixed paraffin-embedded lung tissue specimens from 32 patients across four Japanese institutions (7 non-tumorous, non-fibrotic control lung resections; 12 IPF surgical lung biopsies [SLBs]; 5 right upper-lobe pulmonary apical cap lung cancer resections from asymptomatic patients without lower-lobe fibrosis demonstrating ≥2 years [observed 4–8 years] of radiologic stability; and 8 PPFE specimens [5 SLBs and 3 lung transplant explants]) were profiled on the NanoString CosMx Spatial Molecular Imager (Human 6K Discovery Panel; 6,175 genes across 833 fields of view [FOVs]). Hematoxylin and eosin (H&E) sections, supplemented by Elastica van Gieson staining as needed, were reviewed independently by two pulmonary pathologists (Y.K. and M.Y.), with discrepancies resolved by consensus; every PPFE and apical cap FOV was assigned to Normal (preserved parenchyma), Transition (boundary between preserved parenchyma and fibroelastosis), or Subpleural (dense fibroelastosis) zones. After cell segmentation and transcript assignment, quality control was applied to uncorrected raw RNA counts, excluding cells with <50 detected genes, <80 total transcripts, >20% mitochondrial transcripts, >0.005 negative-probe fraction, or a detected-gene-to-total-transcript ratio <0.15; to mitigate doublets and segmentation artifacts, cells exceeding the 99.5th percentile of detected genes or total transcripts within each analysis object were also removed, yielding 591,282 annotated cells after excluding erythrocytes and unclassified cells. To reduce lateral transcript contamination from adjacent cells, a neighbor-corrected matrix (RNA_core) was created by subtracting 35% of the per-gene mean raw count of the 10 nearest neighbor cells within the same FOV (excluding the index cell) from each cell's raw count and flooring negative values at zero. Raw integer counts were retained for quality control and specimen-level pseudobulk differential expression, whereas RNA_core was used for normalization and cell-state classification. RNA_core counts were normalized with SCTransform regressing mitochondrial transcript fraction, integrated across specimens via reciprocal principal component analysis (rPCA; 20 principal components [PCs], using the largest post-QC specimen as reference), clustered using Leiden community detection (resolution = 0.3) on a 15-PC neighbor graph, and embedded with UMAP (E1–E5). Major lineages were assigned by UCell signature scores and cluster majority vote; each lineage was then re-normalized (Seurat LogNormalize on RNA_core), re-clustered, and annotated into fine cell subtypes using canonical lung atlas markers and UCell scores (E6–E10).

**Supplemental Methods E2. Spatial Niche Modeling and Architectural Zonation:** Structural cells were aggregated into 15 categories (Table E3). For each cell, the compositional vector of structural neighbor cells (excluding self) within a 50-µm radius inside the same specimen was computed and partitioned via k-means clustering (k = 10) into 10 structural niches (N1–N10; cells with <5 structural neighbors were designated Sparse; sensitivity analyses were performed at k = 8 and k = 12). Each FOV was divided into 50 × 50 µm grids, and grid-level niche area shares were assigned by majority vote. Lymphoid aggregates were identified using a 50-µm / 5-cell density search, defining aggregates of ≥10 lymphocytes as N11 (N11a: 10–29 cells; N11b: ≥30 cells; pooled for figure display). Cells within the convex hull or ≤25 µm of aggregate lymphocytes were assigned to the immune niche, and grids with ≥50% immune-niche cells were labeled N11. Active-front continuity combined Interface (N1) and Fibrotic core (N8) grids, defining two N1/N8 grids as connected when their centroids lay ≤80 µm apart; continuity was the fraction of all N1 + N8 grids residing in the largest connected component. To control for differences in tissue area across specimens, a 2.037 × 2.037 mm virtual tissue-microarray (TMA) window matched to IPF TMA core size was applied; when a specimen's maximum dimension exceeded 1.25× the window width, 50 random window placements were attempted, retaining windows with ≥80 total grids and ≥10 N1 + N8 grids and averaging continuity per specimen (full areas were analyzed for smaller specimens). For signed-distance lymphocyte profiling, N2 and N4 grids were designated alveolar-side and N3, N5, N7, and N9 grids scar-side (N11 grids inherited the side of the nearest alveolar- or scar-side grid). Distance to the nearest N1/N8 centroid was signed negative on the scar side, positive on the alveolar side, and zero on N1 + N8 (bands: 0–50, 50–100, 100–150, 150–250, and >250 µm). Within >0 to 150 µm on both sides (requiring ≥10 grids per side), within-PPFE scar-minus-alveolar lymphocyte density differences were tested by exact sign-flip permutation.

**Supplemental Methods E3. Alveolar Epithelial States, Fibrosis Index, Proliferation Slope, and Basaloid Proximity:** AT2-family cells comprised canonical AT2, AT2 transitional, and AT2 proliferating cells. Aberrant AT2-family (AAT2) cells were operationally defined as an AT2-lineage state—rather than an independent cell lineage—exceeding the 90th percentile of control AT2-family cells on both standardized Epithelial remodeling (z ≥ −0.105) and Epithelial adhesion (z ≥ 0.385) module scores (Table E2, guided by prior atlases and ontology [E7, E8, E11, E12]), with 85th and 95th percentile sensitivity checks. Five fixed epithelial programs (Alveolar identity, Epithelial remodeling, Basal-like epithelial, Epithelial adhesion, and AT2 proliferation-associated; Table E2) were scored as equal-weighted means of log-normalized RNA_core expression across measurable genes. For representative transition-zone zooms, intracellular ITGB6, GDF15, ANGPTL4, KRT8, and EPCAM transcript coordinates were overlaid onto cell segmentation polygons. To screen injured-epithelial ligands (AT2 transitional + aberrant basaloid), ligands from CellChatDB.human (Secreted Signaling and Cell-Cell Contact) were filtered for signal-to-background ratio (SBR, mean count divided by median per-gene mean across all genes) ≥ 1.5, injured-epithelium CP10k ≥ adjacent (15–30 µm) non-I03 fibroblast CP10k, and exclusion of immunoglobulin genes (yielding 32 candidates). Specimens with ≥20 interface injured epithelial cells were pseudobulked as log₂[(count + 0.5) / total × 10,000] and compared by specimen-level permutation; BH q < 0.10 candidates were evaluated against up to 20 expression-matched control genes for linkage to adjacent fibroblast responses. Local Fibrosis Index (FI) was defined per FOV as the fraction of all cells belonging to six fibroblast subtypes (Alveolar, Adventitial, Subpleural, Activated fibrotic, Inflammatory, and Myofibroblast) and binned using quartiles derived across the 493 PPFE and apical cap FOVs (0.376, 0.436, 0.484). Within each specimen-FI stratum containing ≥30 alveolar epithelial cells (AT1, AT2, AT2 proliferating, AT2 transitional, aberrant basaloid), raw counts of measurable proliferation genes (MKI67, TOP2A, PCNA, MCM2) were pseudobulked, expressed as log₂[(count + 0.5) / n_cells / median_all_genes], and averaged as per-gene z-scores; linear slopes across ≥3 evaluable strata were compared by specimen-level mean-difference permutation and correlated with %FVC. Aberrant basaloid proximity quantified the specimen-level percentage of AT2-family cells with ≥1 aberrant basaloid cell within 40 µm (AAT2 vs non-AAT2, across diseases, and SLB-only sensitivity).

**Supplemental Methods E4. Mesenchymal Remodeling, Interface Response, and Inflammatory Fibroblast Subclustering:** To test the adventitial-like shift of alveolar fibroblasts inside near-normal alveoli (N2) reported previously (E6), GREM1 was excluded for failing quality gating (SBR = 0.77), leaving a 3-gene score (IGF1, COL14A1, SFRP2; Table E2). Fibroblast ECM modules—Matrix remodeling (6 genes), Elastic fiber assembly (4 genes), and Collagen synthesis (3 genes; Table E2; ELN and LOXL1 are absent from the 6K panel)—were calculated in FOVs containing ≥30 fibroblasts (across the 6 fibroblast subtypes) as log₂(1 + CP10k) of pooled module counts and averaged per specimen. The 6 Matrix remodeling genes were prioritized from candidates upregulated in PPFE versus IPF in both CosMx and external snRNA-seq and were therefore distinguished from independent external validation. For AAT2 distance gradients (Figure 3D), fibroblasts were binned by nearest-AAT2 distance (0–15, 15–30, 30–50, 50–100, and >100 µm), pseudobulked per bin, and scored as the mean log₂ ratio over per-gene background median; the <15-µm bin was excluded from slope testing to guard against lateral transcript spillover. For interface-fibroblast discovery (Figure 3E), within-specimen 15–30 µm minus >100 µm expression differences in non-I03 fibroblasts relative to injured epithelium (AAT2 + aberrant basaloid) were stratified by local injured-epithelial count across 397 genes passing non-I03 fibroblast SBR ≥ 1.5, fibroblast CP10k ≥ injured epithelium CP10k, and immunoglobulin exclusion, with BH correction. The IGFBP3/MMP11 2-gene score averaged per-gene log₂[(count + 0.5) / total × 10,000], and within-zone differences were compared by exact sign-flip tests. All 21,761 inflammatory fibroblasts were subclustered into I01–I07 on RNA_core (PCA trained on up to 1,000 cells/specimen; up to 2,000 variable genes; 30 PCs; k = 30; resolution = 0.4; sensitivity at resolutions 0.2, 0.6, and raw RNA), excluding THBS1, INHBA, MT2A, and TIMP1 from clustering features without disease labels. Elastogenesis (18 genes) and Matrix retention (7 genes; Table E2) used specimen-averaged SCT UCell scores compared within PPFE (≥30 cells/group) by paired exact signed-rank test. Transcriptional orthogonality between Interface FB (≤30 µm vs >100 µm non-I03 FB) and I03 (I03 vs other FB) was assessed by Spearman rank correlation across expressed fibroblast genes (mean count ≥1.5× all-gene median).

**Supplemental Methods E5. Immune Profiling and Lymphoid–Stromal Niche Analysis:** Immune subtypes were annotated using canonical markers (E6–E8). Specimen-level interstitial macrophage (IM) raw counts were pseudobulked and compared between PPFE and IPF using edgeR robust quasi-likelihood models with BH correction. Peri-N11 (0–50 µm) versus far (>150 µm) combined monocyte + IM tissue densities were compared within specimens. For intra- versus extra-N11 non-I03 fibroblast *CCL19*, cells inside (N11a/N11b) and outside N11 were matched on their underlying structural niche within each specimen (requiring ≥30 cells inside and outside), pseudobulked as log₂(1 + CP10k), weighted by intra-N11 fibroblast count, evaluated by two-sided sign-flip permutation (≥4 specimens), and benchmarked against 100 expression-matched control genes. A spillover sensitivity analysis excluded fibroblasts within ≤30 µm of dendritic cells or ≤15 µm of B, plasma, or T cells. Representative spatial maps overlaid *APOE*, *CD68*, *CCL19*, *CXCL13*, and *CCL21* transcript coordinates onto cell polygons, defining *APOE*-high IMs as raw *APOE* count ≥3 and *CCL19*+ intra-N11 fibroblasts as raw *CCL19* count ≥1.

**Supplemental Methods E6. Vascular and Lymphatic Endothelial Analysis:** Endothelial subtypes (capillary, arteriole, venous, systemic-type/peribronchial, and lymphatic ECs) were verified against lung atlases (E6–E9), using total blood ECs as the denominator for blood EC subtypes and total ECs for lymphatic ECs. For marker evaluation (SBR ≥ 1.5), genes were classified as *strict* (EC CP10k ≥ 1.5× maximum non-EC lineage CP10k) or *broad* (1.0–1.5×); *broad* genes exhibiting concordant shifts ≥50% of the target shift in canonical non-EC lineage markers were flagged for potential contamination. Niche shares and observed/expected (O/E) ratios (target niche share divided by all-EC niche share, excluding Sparse) were computed for total, *PLVAP*+, and *COL15A1*+ (raw count ≥1) systemic-type ECs. Paired 0–50 µm neighborhood analyses (30-µm sensitivity; up to 80 nearest neighbors, zero-distance excluded, multi-anchor duplicates retained) compared systemic-type versus capillary ECs within PPFE specimens having ≥10 cells of each type using paired Wilcoxon signed-rank tests with BH correction.

**Supplemental Methods E7. Distance-Weighted Spatial Cell–Cell Communication (CellChat):** Spatial communication used CellChat v1.6.1 and CellChatDB.human (E13). Hub 1 separated Injured Epi (AAT2, AT2 transitional, aberrant basaloid), Canonical Epi (AT1, AT2, AT2 proliferating), I03, Interface FB (non-I03 FB ≤30 µm from Injured Epi), and Far FB (>100 µm). Hub 2 separated intra-N11 fibroblasts, intra-N11 lymphocytes, extra-N11 fibroblasts, peri-N11 (≤50 µm) and far (>150 µm) myeloid cells (IMs, *SPP1*+ macrophages, monocytes), and ECs. Per-FOV runs required ≥3 cells/group, ≥20 total cells, and ≥2 groups, using log(1 + CP10k), truncated mean (trim = 0.1), and 100 bootstraps. Specimen-level endothelial CellChat required ≥5 cells/group, subsampled non-anchor groups to ≤600 cells for expression inference (30 bootstraps), and computed spatial weights on unsampled cells. Built-in CellChat distance and population-size weights were disabled; external Gaussian weights averaged exp[−(*d*/60)²] across up to *K*_NN = 30 nearest receiver cells within 120 µm (sensitivity: *K*_NN = 15, 50 µm, *σ* = 25 µm). Retained ligand–receptor pairs required all essential subunits on panel, sender/receiver SBR ≥ 1.5 relative to negative probes, and exclusion of epithelial-marker and immunoglobulin spillover pairs on Interface FB. Weighted probabilities were averaged equally across evaluable FOVs per specimen (0 for evaluable undetected pairs; unevaluable FOVs excluded; shared FOVs for within-specimen controls). Between-group specimen permutations required ≥3 specimens/group with detection in ≥2 specimens of ≥1 group; within-specimen contrasts used sign-flip tests, with BH *q* < 0.10 defining exploratory candidates and unadjusted *P* values treated as nominal.

**Supplemental Methods E8. External snRNA-seq Replication:** For external AAT2 replication, public snRNA-seq datasets GSE301982 (PPFE and controls; 47 libraries) and GSE286182 (IPF and controls; 55 libraries) were integrated via Seurat rPCA referencing GSE301982; remodeling and adhesion scores were *z*-standardized within each dataset using its own control 90th-percentile thresholds, and donor-level AAT2 shares were compared by Kruskal–Wallis and Holm-adjusted Wilcoxon tests. For expression replication (Matrix remodeling, *IGFBP3/MMP11*, 5 contractile genes, and non-alveolar macrophage *APOE* [donor-mean log(1 + CP10k)]), donor-level difference-in-differences (*DiD*) contrasted disease-minus-control shifts relative to each study's matched controls (E6). All analyses were conducted in R.

**SUPPLEMENTAL REFERENCES**

E1. Hao Y, Stuart T, Kowalski MH, et al. Dictionary learning for integrative, multimodal and scalable single-cell analysis. Nat Biotechnol 2024;42:293–304.

E2. Hafemeister C, Satija R. Normalization and variance stabilization of single-cell RNA-seq data using regularized negative binomial regression. Genome Biol 2019;20:296.

E3. Choudhary S, Satija R. Comparison and evaluation of statistical error models for scRNA-seq. Genome Biol 2022;23:27.

E4. McInnes L, Healy J, Saul N, Großberger L. UMAP: uniform manifold approximation and projection. J Open Source Softw 2018;3:861.

E5. Traag VA, Waltman L, van Eck NJ. From Louvain to Leiden: guaranteeing well-connected communities. Sci Rep 2019;9:5233.

E6. Ruwisch J, Cazes A, Leiber LM, et al. The pleuroparenchymal fibroelastosis atlas reveals aberrant cell states and their zonation as an alternate roadmap to lung fibrosis. Sci Adv 2026;12:eaeb5967.

E7. Adams TS, Schupp JC, Poli S, et al. Single-cell RNA-seq reveals ectopic and aberrant lung-resident cell populations in idiopathic pulmonary fibrosis. Sci Adv 2020;6:eaba1983.

E8. Habermann AC, Gutierrez AJ, Bui LT, et al. Single-cell RNA sequencing reveals profibrotic roles of distinct epithelial and mesenchymal lineages in pulmonary fibrosis. Sci Adv 2020;6:eaba1972.

E9. Vannan A, Lyu R, Williams AL, et al. Spatial transcriptomics identifies molecular niche dysregulation associated with distal lung remodeling in pulmonary fibrosis. Nat Genet 2025;57:647–658.

E10. Andreatta M, Carmona SJ. UCell: robust and scalable single-cell gene signature scoring. Comput Struct Biotechnol J 2021;19:3796–3798.

E11. Gene Ontology Consortium. The Gene Ontology resource: enriching a GOld mine. Nucleic Acids Res 2021;49:D325–D334.

E12. Svobodová B, Löfdahl A, Kadefors M, et al. Collagen VII is associated with airway remodeling, honeycombing, and fibroblast foci in usual interstitial pneumonia/idiopathic pulmonary fibrosis. Am J Pathol 2025;195:1467–1483.

E13. Jin S, Guerrero-Juarez CF, Zhang L, et al. Inference and analysis of cell-cell communication using CellChat. Nat Commun 2021;12:1088.

**SUPPLEMENTAL TABLES**

**Table E1. Anonymized Clinical and Technical Metadata Across All 32 CosMx Lung Specimens**

| **Case ID** | **Group** | **Procurement** | **Slide** | **Age (yr)** | **Sex** | **Smoking** | **BMI (kg/m²)** | **Lobe** | **%FVC** | **Lower CT** | **FOVs** | **Cells** |
| --- | --- | --- | --- | --- | --- | --- | --- | --- | --- | --- | --- | --- |
| Ctrl_1 | Ctrl | Resection | K1 | 77 | M | — | — | — | — | — | 16 | 5,503 |
| Ctrl_2 | Ctrl | Resection | K1 | 74 | M | — | — | — | — | — | 16 | 7,731 |
| Ctrl_3 | Ctrl | Resection | K1 | 77 | F | — | — | — | — | — | 16 | 7,712 |
| Ctrl_4 | Ctrl | Resection | K10 | 59 | F | — | — | — | — | — | 25 | 9,754 |
| Ctrl_5 | Ctrl | Resection | K10 | 72 | M | — | — | — | — | — | 25 | 7,762 |
| Ctrl_6 | Ctrl | Resection | K10 | 47 | F | — | — | — | — | — | 25 | 6,640 |
| Ctrl_7 | Ctrl | Resection | K10 | 71 | F | — | — | — | — | — | 25 | 9,636 |
| IPF_1 | IPF | SLB | K1 | 75 | F | — | — | — | — | — | 16 | 9,831 |
| IPF_2 | IPF | SLB | K1 | 72 | M | — | — | — | — | — | 16 | 11,719 |
| IPF_3 | IPF | SLB | K1 | 76 | M | — | — | — | — | — | 16 | 18,352 |
| IPF_4 | IPF | SLB | K2 | 74 | M | — | — | Lower_segment | — | — | 16 | 14,455 |
| IPF_5 | IPF | SLB | K2 | 63 | M | — | — | Lower_segment | — | — | 16 | 12,700 |
| IPF_6 | IPF | SLB | K2 | 66 | M | — | — | Lower_segment | — | — | 16 | 10,866 |
| IPF_7 | IPF | SLB | K3 | 59 | M | — | — | Lower_segment | — | — | 16 | 14,670 |
| IPF_8 | IPF | SLB | K3 | 74 | M | — | — | Lower_segment | — | — | 16 | 14,276 |
| IPF_9 | IPF | SLB | K3 | 81 | M | — | — | Unspecified | — | — | 16 | 15,707 |
| IPF_10 | IPF | SLB | K4 | 62 | M | — | — | Lower_segment | — | — | 16 | 10,613 |
| IPF_11 | IPF | SLB | K4 | 72 | M | — | — | RML | — | — | 16 | 13,874 |
| IPF_12 | IPF | SLB | K4 | 67 | M | — | — | Lower_segment | — | — | 16 | 12,504 |
| Apical_cap_1 | Apical cap | Resection | F3 | 68 | M | Current | 20.1 | RUL | 92.7 | No | 48 | 26,063 |
| Apical_cap_2 | Apical cap | Resection | K11 | 69 | F | Current | 18.9 | RUL | 120.0 | No | 25 | 18,296 |
| Apical_cap_3 | Apical cap | Resection | K11 | 79 | F | Never | 17.3 | RUL | 152.0 | No | 25 | 15,184 |
| Apical_cap_4 | Apical cap | Resection | K11 | 69 | M | Ex | 21.5 | RUL | 126.0 | No | 25 | 17,635 |
| Apical_cap_5 | Apical cap | Resection | K11 | 74 | F | Never | 16.4 | RUL | 103.0 | No | 25 | 14,138 |
| PPFE_1 | PPFE | Explant | F0 | 43 | M | Never | 12.9 | LUL | 19.6 | Yes | 55 | 35,808 |
| PPFE_2 | PPFE | Explant | F2 | 47 | F | Never | 19.5 | LUL | — | Yes | 48 | 56,843 |
| PPFE_3 | PPFE | Explant | F2 | 35 | M | Never | 13.5 | RUL | 25.4 | Yes | 48 | 49,288 |
| PPFE_4 | PPFE | SLB | F3 | 73 | M | Current | 17.7 | RUL | 57.6 | No | 48 | 25,163 |
| PPFE_5 | PPFE | SLB | K8 | 45 | M | Ex | 23.4 | RUL | 59.1 | No | 50 | 45,328 |
| PPFE_6 | PPFE | SLB | K9 | 68 | M | Ex | 16.6 | RUL | 56.7 | No | 32 | 17,084 |
| PPFE_7 | PPFE | SLB | K9 | 60 | F | Never | 18.4 | RUL | 66.3 | Yes | 32 | 26,021 |
| PPFE_8 | PPFE | SLB | K9 | 68 | M | Never | 19.7 | RUL | 81.1 | No | 32 | 30,126 |

All apical cap specimens (*n* = 5) were right upper lobe (RUL) lung cancer resections showing ≥2 years (observed 4–8 years) of radiologic stability without respiratory symptoms or lower-lobe fibrosis. PPFE_2 had secondary PPFE after bone marrow transplantation and radiotherapy; pre-transplant %FVC was unavailable owing to pneumothorax. *PPFE_6 BMI reflects audited recalculation (16.6 kg/m²).

**Table E2. Gene Programs and Constituent Genes Used in Epithelial and Mesenchymal Analyses**

| **Gene Program (n genes)** | **Constituent Genes** |
| --- | --- |
| **Epithelial Programs** |  |
| Alveolar identity (7) | *SFTPD*, *NAPSA*, *ETV5*, *LAMP3*, *LPCAT1*, *NKX2-1*, *CEBPA* |
| Epithelial remodeling (6) | *KRT17*, *ITGB6*, *LGALS3*, *KRT8*, *KRT18*, *KRT19* |
| Epithelial adhesion (7) | *ITGA6*, *ITGB4*, *LAMB3*, *LAMC2*, *COL17A1*, *PLEC*, *DST* |
| Basal-like epithelial (7) | *KRT17*, *TP63*, *KRT5*, *ITGB6*, *LAMC2*, *LGALS3*, *CEACAM6* |
| AT2 proliferation-associated (8) | *MKI67*, *TOP2A*, *CENPF*, *UBE2C*, *BIRC5*, *TYMS*, *PCLAF*, *STMN1* |
| FI-associated proliferation score (4) | *MKI67*, *TOP2A*, *PCNA*, *MCM2* |
| **Mesenchymal Programs** |  |
| Matrix remodeling (6) | *TIMP1*, *THBS2*, *SFRP4*, *IGFBP3*, *PLAU*, *MMP11* |
| Elastic fiber assembly (4) | *FBLN5*, *EFEMP2*, *MFAP4*, *LOX* |
| Collagen synthesis (3) | *COL1A1*, *COL1A2*, *COL3A1* |
| Elastogenesis (18) | *TGFB1*, *TGFBR1*, *TGFBR2*, *SMAD3*, *FBLN5*, *FBLN1*, *FBLN2*, *EFEMP2*, *FBN1*, *FBN2*, *MFAP4*, *MFAP2*, *MFAP5*, *LTBP1*, *LTBP2*, *LOX*, *LOXL2*, *BMP1* |
| Matrix retention (7) | *TIMP1*, *TIMP3*, *SERPINE1*, *THBS1*, *SPARC*, *SERPINH1*, *PLOD2* |
| N2 Alveolar FB adventitial shift (3) | *IGF1*, *COL14A1*, *SFRP2* |
| Interface response (2) | *IGFBP3*, *MMP11* |

*ELN* and *LOXL1* are not included in the CosMx Human 6K Discovery Panel. *GREM1* (SBR = 0.77) was excluded from the N2 Alveolar FB adventitial-shift module during quality gating.

**Table E3. Fifteen Structural Cell Categories Used for Spatial Niche Modeling**

| **Structural Category** | **Constituent Cell Subtypes** |
| --- | --- |
| **AT1** | **AT1** |
| AT2 | AT2, AT2 proliferating |
| Aberrant epithelium | AT2 transitional, Aberrant basaloid (AB) |
| Airway epithelium | Basal, Goblet, Multiciliated, Secretory, RASC, PNEC, Proliferating airway |
| Activated FB | Activated fibrotic FB |
| **Myofibroblast** | **Myofibroblast** |
| **Alveolar FB** | **Alveolar FB** |
| **Adventitial FB** | **Adventitial FB** |
| **Subpleural FB** | **Subpleural FB** |
| **Inflammatory FB** | **Inflammatory FB** |
| Smooth muscle | Smooth muscle cell (SMC) |
| **Pericyte** | **Pericyte** |
| **Capillary EC** | **Capillary EC** |
| Larger-vessel EC | Arteriole EC, Venous EC, Peribronchial EC |
| **Lymphatic EC** | **Lymphatic EC** |

Abbreviations: AT1/AT2 = alveolar type 1/2 epithelial cells; EC = endothelial cell; FB = fibroblast; PNEC = pulmonary neuroendocrine cell; RASC = respiratory airway secretory cell.

**ONLINE SUPPLEMENTAL FIGURES**

**Figure E1**

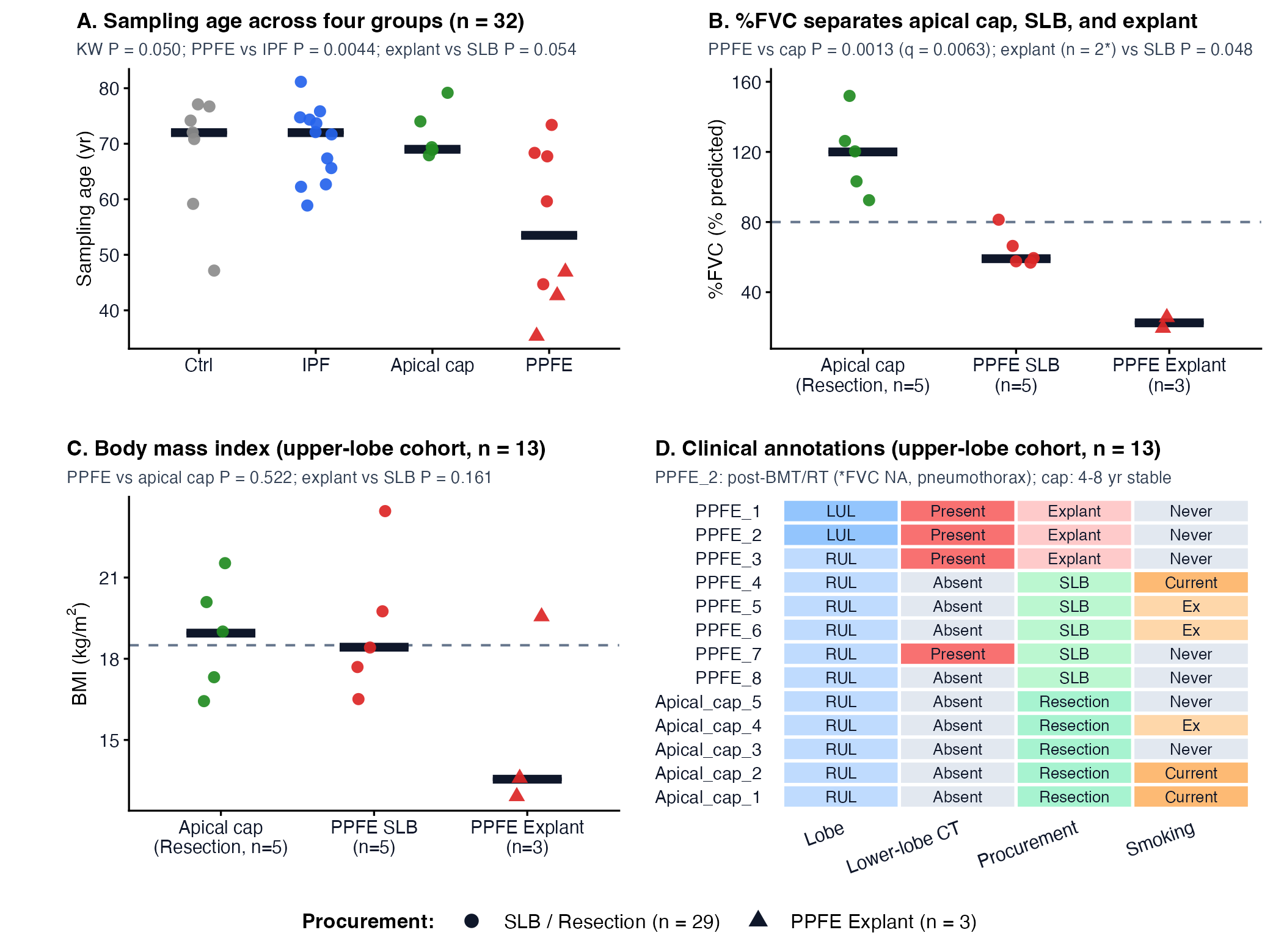

**Figure E1. Clinical characteristics and specimen annotations across the 32-specimen CosMx cohort.** **(A)** Sampling age across all four groups (*n* = 32; circles = SLB or lung cancer resection, triangles = PPFE transplant explant). **(B)** Pre-sampling %FVC separating stable apical cap (*n* = 5), PPFE SLB (*n* = 5), and PPFE explant (*n* = 2 with spirometry; *PPFE_2* pre-transplant FVC unavailable because of pneumothorax). **(C)** Body mass index (BMI) across the upper-lobe fibroelastosis cohort (*n* = 13). **(D)** Specimen-level clinical annotation matrix showing sampling lobe, radiologic lower-lobe CT lesions, procurement method, and smoking history across the 13 upper-lobe specimens.

**Figure E2**

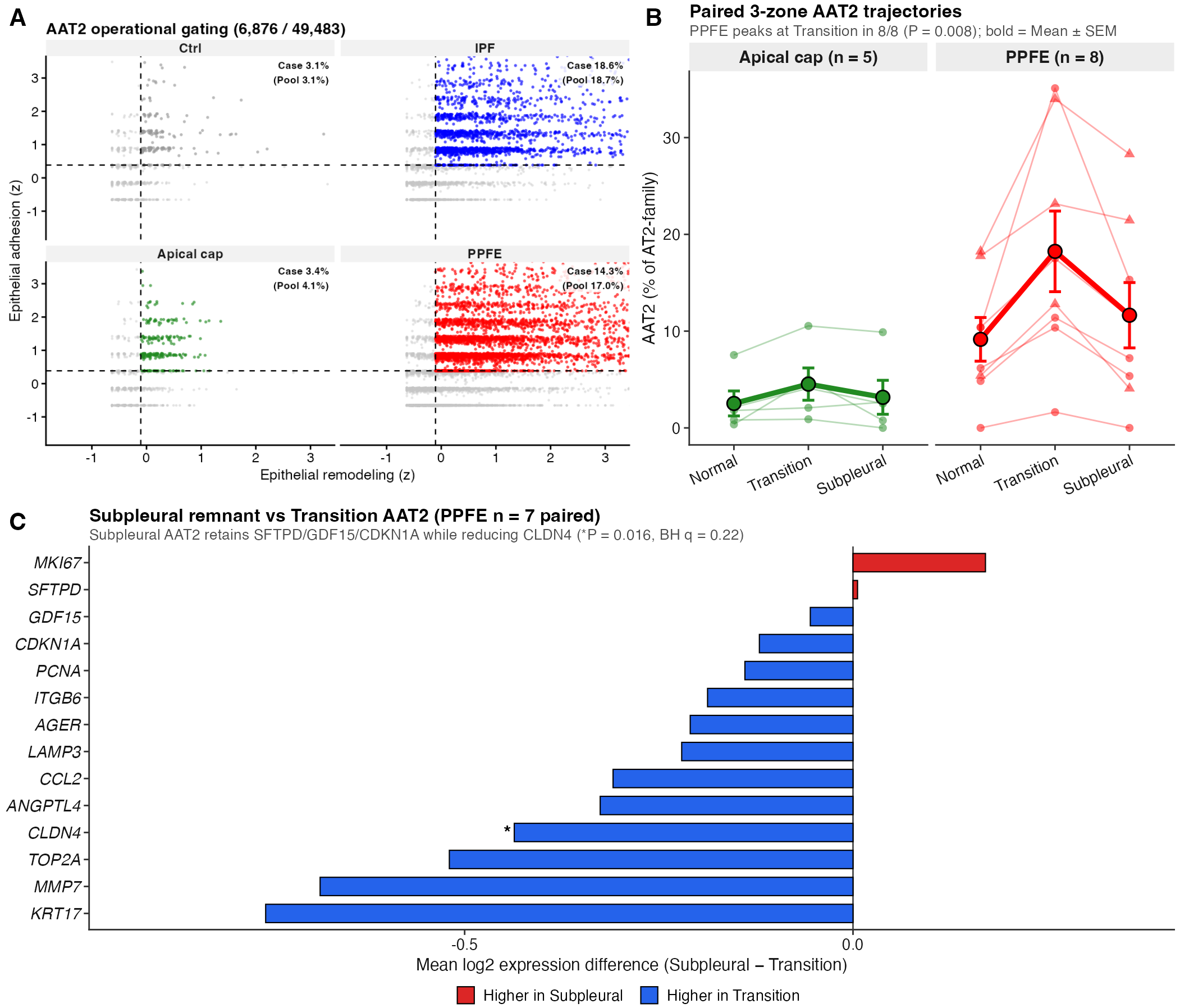

**Figure E2. Operational AAT2 gating and subpleural remnant AAT2 characterization.** **(A)** Operational gating of 6,876 AAT2 cells from 49,483 AT2-family cells using epithelial remodeling (*z* ≥ −0.105) and adhesion (*z* ≥ 0.385) module scores across all four groups. **(B)** Paired specimen-level 3-zone AAT2 trajectories (Normal → Transition → Subpleural; faded = individual specimens, bold = mean ± SEM) confirming transition-zone peaking in 8/8 PPFE specimens (*P* = 0.008) versus flat profiles in apical cap (*n* = 5). **(C)** Paired subpleural remnant versus transition-zone AAT2 marker comparison across *n* = 7 PPFE specimens showing retention of *SFTPD*, *GDF15*, and *CDKN1A* with reduced *CLDN4* (*P* = 0.016, BH *q* = 0.22).

**Figure E3**

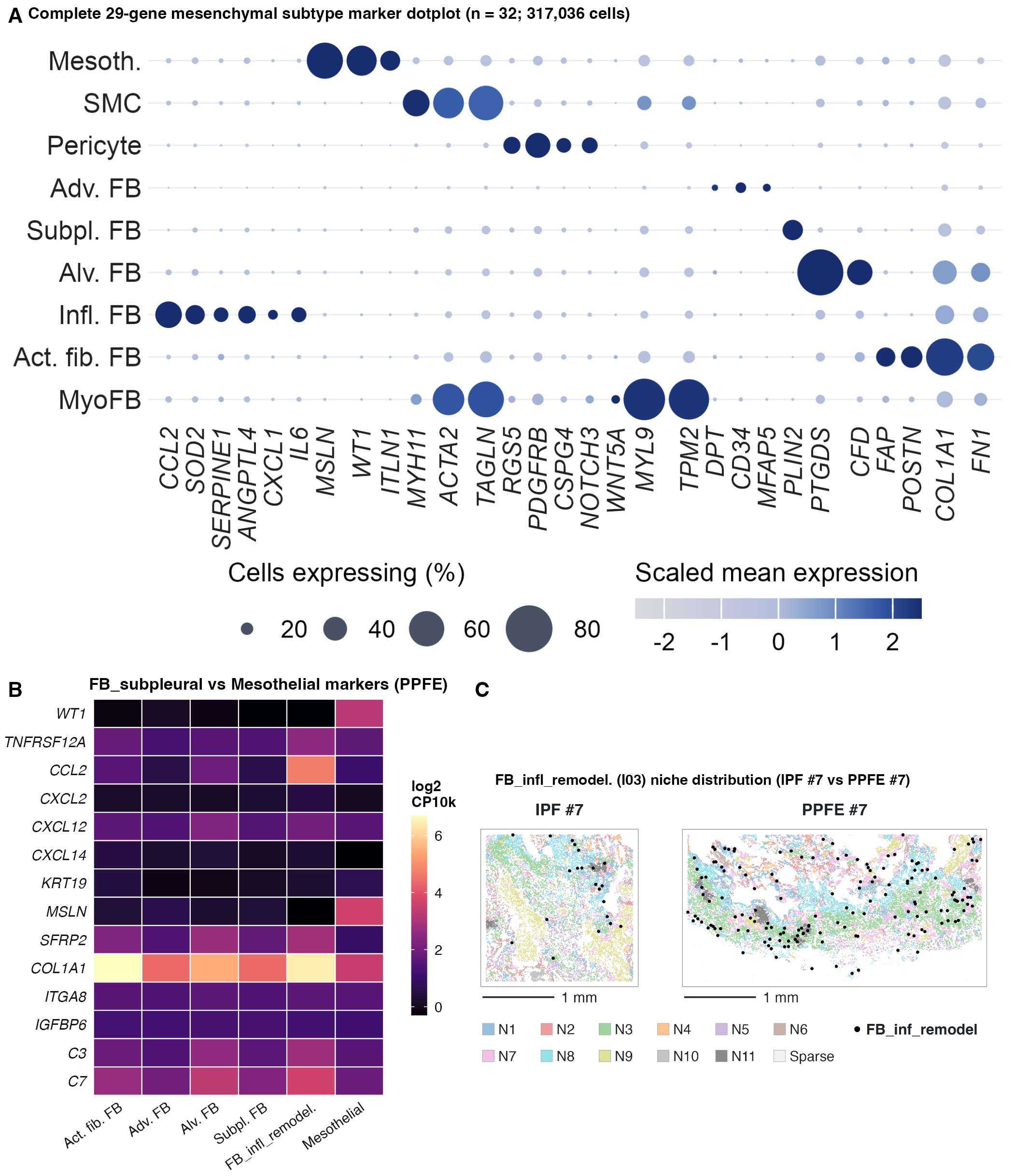

**Figure E3. Complete 29-gene mesenchymal subtype marker dotplot, *FB_subpleural* (*WT1*-negative) validation, and equal-scale *FB_infl_remodel.* (I03) niche distribution.** **(A)** Scaled mean expression and detection fraction of 29 canonical mesenchymal markers across all 9 mesenchymal subtypes (*n* = 32 specimens, 317,036 cells). **(B)** *FB_subpleural* versus mesothelial (*WT1*/*MSLN*-positive) and stromal subtype marker validation in PPFE. **(C)** Equal-scale (1:1 physical) spatial niche maps overlaid with *FB_infl_remodel.* (I03, black dots) in IPF #7 versus PPFE #7 (scale bars: 1 mm).

**Figure E4**

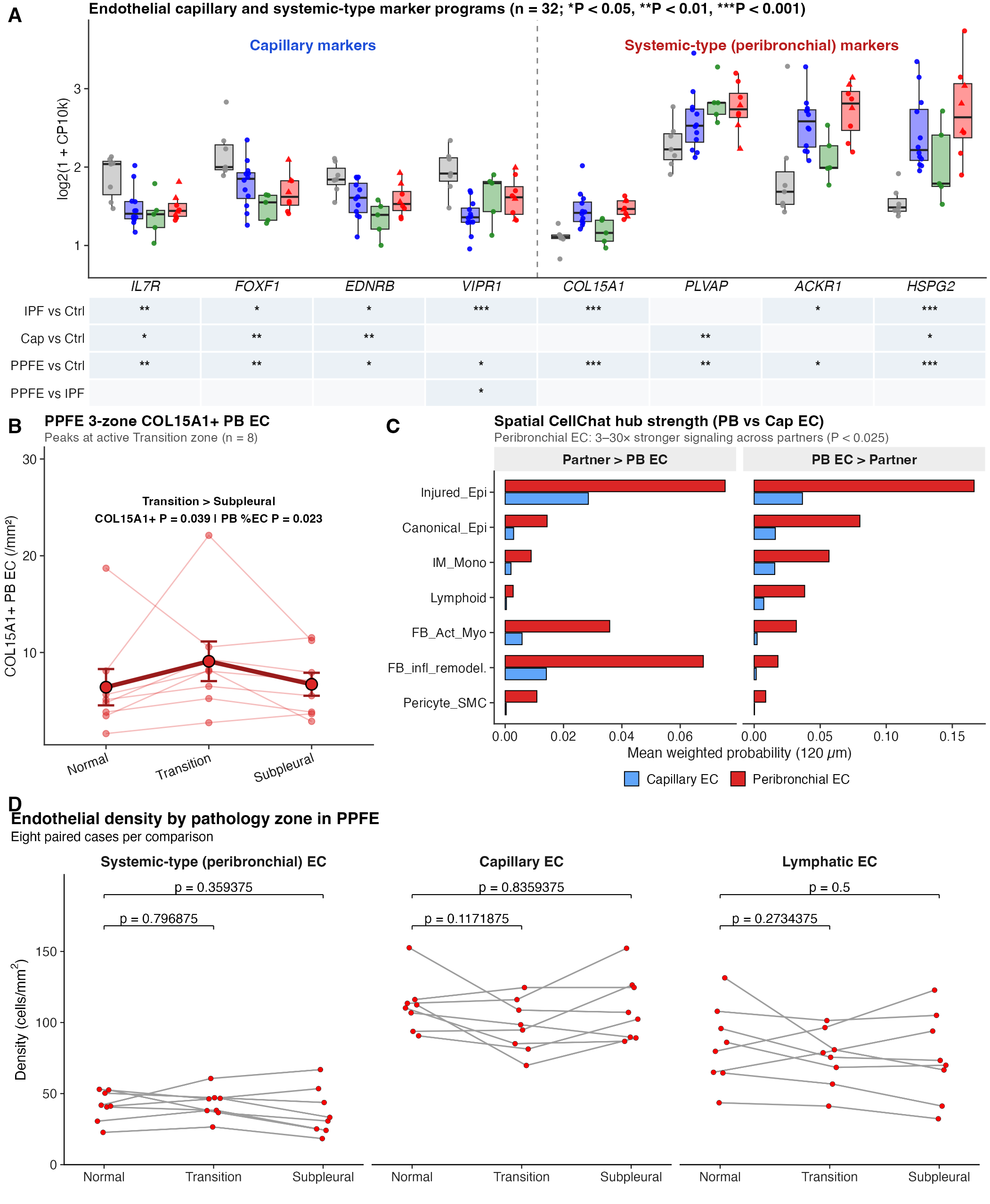

**Figure E4. Endothelial capillary and systemic-type marker programs, PPFE 3-zone peribronchial endothelial peak, and spatial CellChat hub strength.** **(A)** Specimen-level expression (log2[1 + CP10k]) of four capillary (*IL7R, FOXF1, EDNRB, VIPR1*) and four systemic-type peribronchial (*COL15A1, PLVAP, ACKR1, HSPG2*) endothelial markers across *n* = 32 specimens with four-contrast nominal significance matrix (∗*P* < 0.05, ∗∗*P* < 0.01, ∗∗∗*P* < 0.001). **(B)** Paired PPFE 3-zone *COL15A1*+ peribronchial endothelial density showing peaking at the active transition zone (Transition > Subpleural *P* = 0.039; peribronchial %EC *P* = 0.023; bold = mean ± SEM). **(C)** Distance-weighted spatial CellChat partner signaling strength (120 µm kernel) comparing peribronchial versus capillary endothelial cells across all cellular partners (3–30× stronger across partners, *P* < 0.025). **(D)** Paired endothelial subtype tissue densities across Normal, Transition, and Subpleural zones in all 8 PPFE specimens.

**Figure E5**

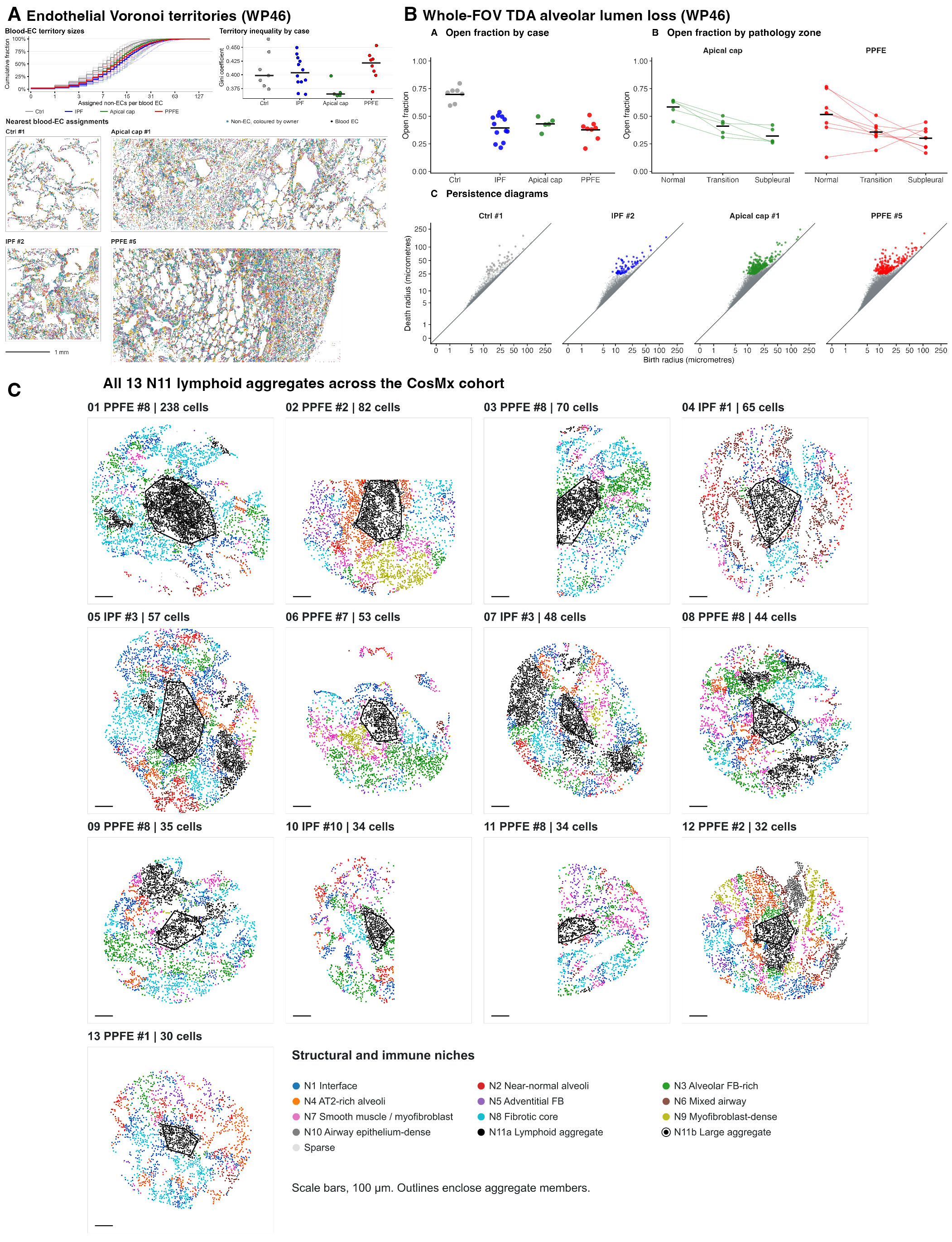

**Figure E5. Endothelial Voronoi territories, whole-FOV topological data analysis (TDA) alveolar lumen loss, and all 13 *N11* lymphoid niches.** **(A)** Endothelial Voronoi territory size distributions, Gini inequality coefficients, and representative equal-scale territory maps across four disease groups (scale bar: 1 mm). **(B)** Whole-FOV open alveolar lumen fraction by disease group and pathology zone alongside TDA persistence diagrams confirming alveolar lumen obliteration across progressive fibrosis. **(C)** Spatial niche maps of all 13 *N11* lymphoid niches detected across the 32-specimen CosMx cohort (scale bars: 100 µm).

**Figure E6**

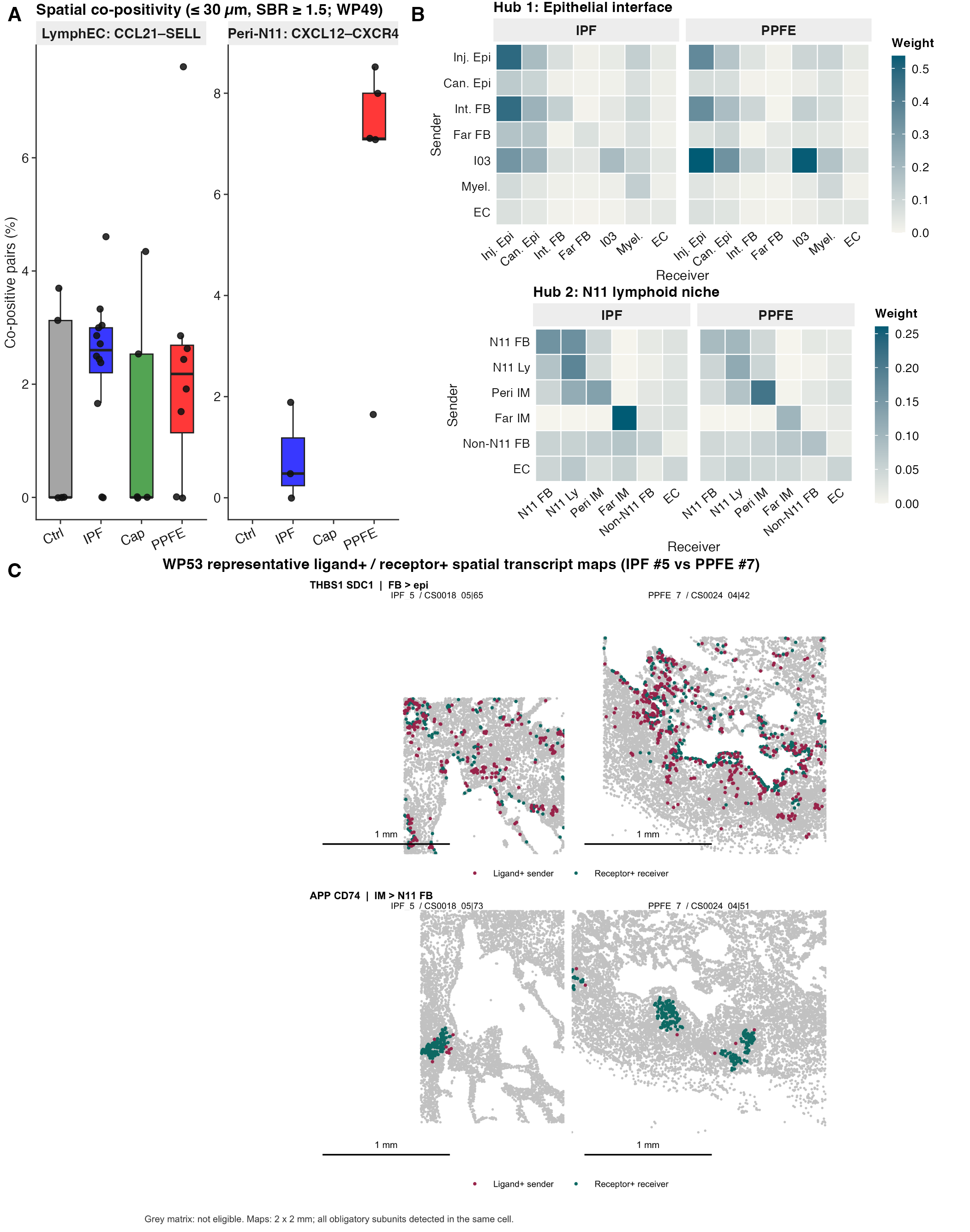

**Figure E6. Spatial ligand–receptor co-positivity and directional hub networks and spatial transcript maps.** **(A)** Spatial co-positivity (≤ 30 µm) of measurable ligand–receptor circuits passing the CosMx 6K SBR ≥ 1.5 gate. **(B)** Mean distance-weighted directional communication heatmaps across cell states for Hub 1 (epithelial interface) and Hub 2 (*N11* lymphoid niche) in IPF versus PPFE. **(C)** Representative 2 × 2 mm spatial maps of ligand-positive sender and receptor-positive receiver cells for *THBS1–SDC1* (FB → Epi) and *APP–CD74* (interstitial macrophage → N11 FB) in IPF #5 versus PPFE #7 (scale bars: 1 mm).
